# Conformational convergence of structurally distinct cancer-associated GLUT5 mutations promote fructose capture and retention

**DOI:** 10.64898/2026.12.08.771892

**Authors:** Mariia Feshyna, Anil Mhashal, Laura Orellana

## Abstract

GLUT5 (SLC2A5) is frequently upregulated in tumors, but the functional consequences of cancer-associated missense variation in this fructose transporter remain largely unexplored. Here, we combined raw and conservation-weighted three-dimensional mutation clustering with elastic-network analysis, state-specific conserved contacts, and coevolutionary network context to identify recurrent variants positioned at mechanically constrained and interconnected regions of GLUT5. Three representative substitutions - R131K, G199E, and G286S - were selected for replicated atomistic molecular-dynamics simulations in inward- and outward-open, apo and fructose-bound states. The mutants showed state-dependent changes in conformational heterogeneity and an overall reweighting toward more inward-like sampling, accompanied by remodeled gate dynamics, TM7 bending, and central-pocket geometry. Fructose coordination and retention were consistently strengthened in the mutant systems, most prominently for R131K, which displayed an expanded hydrogen-bond network, increased pocket burial, and strongly reduced ligand escape. Together, the results support a conformational-convergence model in which structurally distinct cancer-associated variants perturb different points of a shared transport network yet produce a related substrate-retaining phenotype. These simulations generate a testable “fructose-trap” hypothesis involving an affinity-turnover trade-off rather than directly suggesting increased transport flux.

## Introduction

Glucose transporters (GLUTs), encoded by members of the SLC2 gene family, are facilitative membrane transporters belonging to the major facilitator superfamily (MFS) that mediate cellular uptake of glucose and other monosaccharides^[1]^. Among the 14 human GLUT family members, GLUT5, encoded by SLC2A5, is distinguished by its strong substrate preference for fructose, with little or no detectable transport of glucose or galactose^[2,3]^. GLUT5 is best characterized for its role in intestinal fructose absorption, where it is highly expressed at the apical membrane of enterocytes and is essential for efficient dietary fructose uptake^[4]^, but is also expressed in a range of other tissues ^[2,5,6]^.

Beyond its physiological role, increased GLUT5 expression and fructose utilization have been reported in several cancers, including acute myeloid leukemia, lung cancer, and ovarian cancer, where they have been associated with enhanced tumor metabolism, growth, and poorer clinical outcome^[7,8,9]^. These findings suggest that GLUT5-dependent fructose utilization can provide a metabolic advantage in selected tumor types, expanding their capacity to use fructose as an alternative carbon source^[10,11]^.

Like other members of the SLC2 family, GLUT5 adopts the conserved MFS fold of 12 transmembrane α-helices arranged into two pseudo symmetrical domains — the N-terminal (TM1–6) and C-terminal (TM7–12) halves surrounding a central substrate-binding cavity^[12,13]^. Transport follows an alternating-access mechanism in which coordinated movements of the N- and C-terminal domains expose the binding site alternately to the extracellular and cytoplasmic sides^[13,14]^.

In GLUT5, global domain reorientation is coupled to local gating motions, particularly within TM7 and TM10, which contribute to extracellular and intracellular gate rearrangements and facilitate the transition between outward- and inward-facing states ^[12,15]^. Within the central cavity, conserved residues including Gln166, Gln287, Gln288, Asn324 and Trp419 contribute to substrate recognition ^[12]^. Functional studies identified Gln166 as a key determinant of substrate recognition, with substitution at this position shifting binding preference from fructose toward glucose ^[12]^. Ser391 also contributes directly to fructose coordination, and its mutation weakens fructose binding ^[15]^.

Thus, GLUT5 transport depends on coupling between substrate recognition, local helix rearrangements, and global domain motions, making its function sensitive to perturbations of residues involved in this structural network ^[12,15]^. Mutations can affect transporter function in both substrate-coordinating residues and more distant structural regions through changes in substrate recognition, local packing, stability, gating, or conformational equilibria. Mutagenesis studies across the GLUT family illustrate this structural sensitivity. In GLUT5, comparison with GLUT7 identified extracellular loop 1 and TMs 5, 7, 8, 9, and 10 as important for fructose transport, while substitutions such as Q166E and I173V altered transport activity ^[16]^. Earlier GLUT1/GLUT5 chimera studies similarly showed that fructose specificity depends on contributions from both N- and C-terminal regions rather than a single local site ^[17]^. Mutations outside the binding cavity can also alter conformational behavior. In GLUT1, T295M preferentially impaired glucose efflux while preserving membrane localization, consistent with altered gating ^[18]^. Tyr293 substitution stabilized an outward-facing conformation, whereas mutation of Pro385 reduced transport by limiting conformational flexibility ^[19,20]^. In GLUT4, mutation of the conserved Arg333/Arg334 pair strongly reduced transport while largely preserving inhibitor binding, supporting a role in conformational transitions rather than substrate recognition ^[21]^. Likewise, homology-scanning between GLUT1 and GLUT4 showed that TM6 determines GLUT1-like trans-acceleration, directly linking transmembrane-helix sequence to transport-cycle kinetics ^[22]^. Together, these studies show that GLUT5 function can be altered through both local substrate-recognition effects and longer-range changes in gating, flexibility, and conformational coupling.

GLUT5 provides a particularly informative system for investigating structure-function relationships within the GLUT family. Unlike most GLUT transporters, GLUT5 is highly selective for fructose and was the first GLUT family member for which both outward- and inward-open structures were determined. Despite growing recognition that GLUT-family transporters are dysregulated in cancer, the many missense mutations reported in cancer-genomics databases such as COSMIC have, to our knowledge, not been systematically integrated with structural clustering, evolutionary conservation, and intrinsic transporter dynamics. In previous work, we showed that spatially distinct cancer-associated mutations can converge on related conformational phenotypes in both oncogenic and non-oncogenic proteins ^[23,24]^. Here, we combine three-dimensional mutation mapping with conservation, transition-relevant elastic-network modes, residue-correlation networks, and coevolutionary context to prioritize GLUT5 variants for atomistic study. We then test whether three structurally distant substitutions - R131K, G199E, and G286S - perturb the transport landscape through distinct local mechanisms but converge on a shared conformational and ligand-retention phenotype.

## Results

### The conserved prokaryotic-eukaryotic structural ensemble captures the sugar-porter transport cycle

To understand whether and which point mutations alter GLUT5 stability, we first analyzed the global motions captured by experimental structures of the sugar-porter family. Despite substantial diversity in substrate specificity and phylogenetic origin, members of this family retain a highly conserved 12-transmembrane-helix fold and populate a common series of alternating-access conformations. In our previous work on the malaria hexose transporter PfHT1, a structural ensemble combining mammalian GLUTs with evolutionarily distant sugar-porter homologs reconstructed the conformational cycle and provided a low-dimensional framework for the global rocker-switch transition^[25]^. Principal-component analysis of the conserved MFS core in that ensemble identified a dominant PC1 accounting for approximately 65% of the structural variance and tracking the outward-to-inward rocker-switch motion across experimentally determined states.

Here, we expanded this strategy to an updated larger ensemble of 24 GLUT-family and homologous sugar-transporter structures spanning outward-open, outward-occluded, fully occluded, inward-occluded, and inward-open conformations. After alignment of the conserved structural core to the outward-open GLUT5 reference structure (4YBQ) ^[25, 26]^, PCA again recovered the rocker-switch motion driving the transport cycle as the dominant source of structural variance. The first two components accounted for approximately 74% of the total variance (PC1 = 60.39%; PC2 = 13.14%). PC1 predominantly described the global rocker-switch displacement of the N- and C-terminal six-helix bundles, ordering structures along the major alternating-access coordinate from outward-open to inward-open states. The close agreement with our previous sugar-porter ensemble analysis supports the interpretation of PC1 as a robust, family-wide conformational coordinate rather than a dataset-specific mode.

PC2 captured a secondary source of structural variation that mainly separated eukaryotic GLUT structures from bacterial and parasitic homologs, reflecting differences in the intracellular helical architecture rather than progression along the principal transport coordinate. Together, PC1 and PC2 organize the reference structures into a conformational continuum consistent with their annotated transport states and therefore provide an experimentally anchored framework for interpreting subsequent GLUT5 MD trajectories of prioritized mutations. The complete structural ensemble and corresponding PC1 positions are listed in Supplementary Table S3.

### Cancer-associated GLUT5 mutations form recurrent structural hotspots

Next, we analyzed how mutations deposited in cancer databases distribute in the GLUT5 structure, in order to identify any patterns or asymmetries suggestive of evolutionary selection. Among 720 unique tumor samples with reported SLC2A5 alterations in COSMIC, 212 carried missense substitutions affecting 141 residue positions. Then we examined the unweighted three-dimensional distribution of mutations on the reference outward-open structure 4YBQ. Recurrent variants were not uniformly distributed, but accumulated in discrete regions including TM1-TM2, TM3-TM4, TM6, ICH2, TM7, and the TM10-TM11 region. The densest local cluster was centered on TM6 around P192, D195, G197, and G199/G200, while a second prominent hotspot occupied TM4 around R131-L140 (Figure 2A-B; Supplementary Figure S1A; Supplementary Table S2).

**Figure 1.**
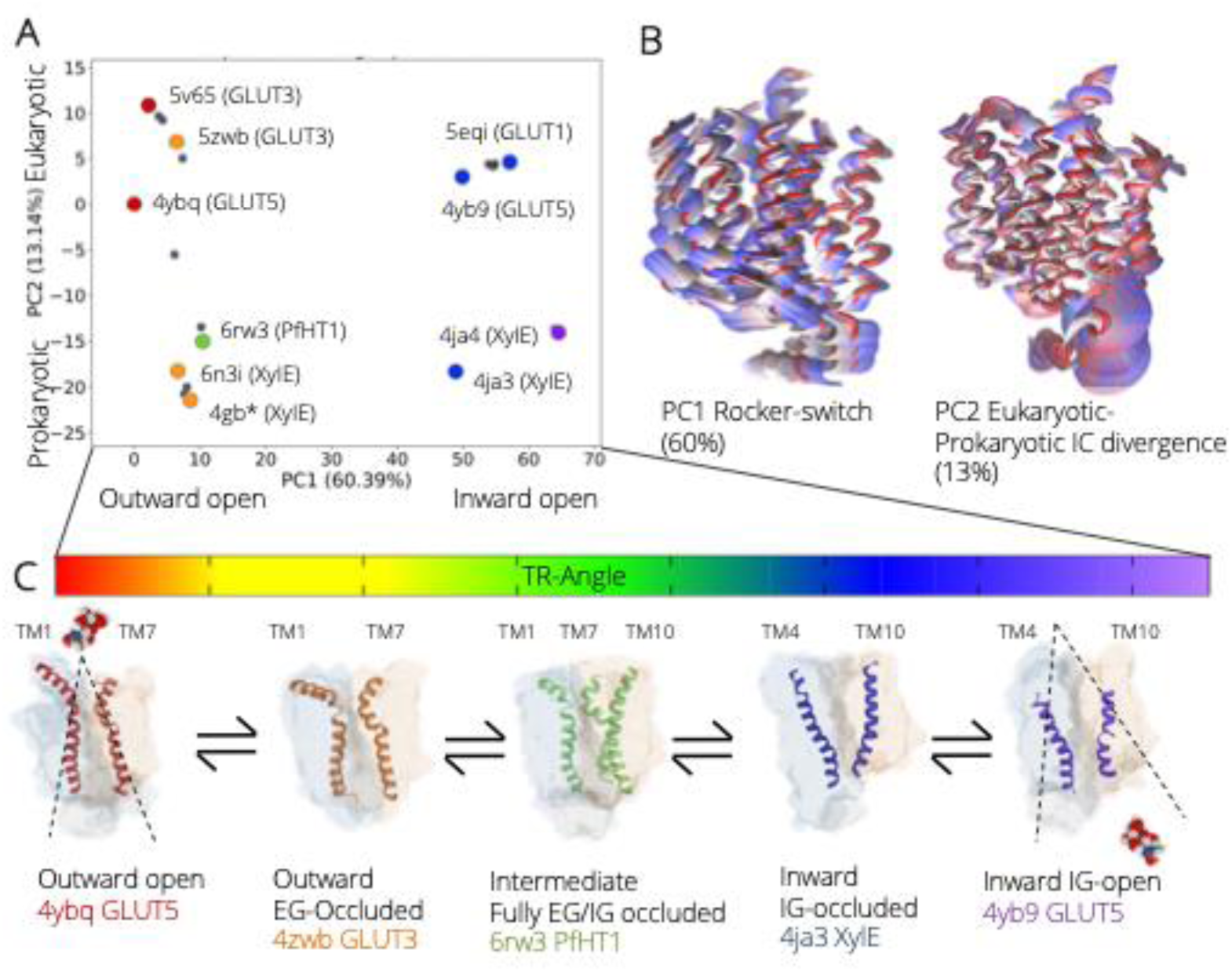
GLUT family structural ensemble captures the conformational transport cycle. **(A)** Principal component analysis (PCA) of a 24-structure sugar-porter reference ensemble, projected onto the first two principal components. PC1 separates outward-open and inward-open conformations and describes the global rocker-switch motion, whereas PC2 captures conformational differences between eukaryotic and prokaryotic transporters. Selected representative structures are labeled. **(B)** Structural representation of the dominant motions associated with PC1 and PC2, illustrating the large-scale interdomain rearrangement along PC1 and the eukaryotic–prokaryotic conformational divergence along PC2. **(C)** Representative structures spanning the sugar-transporter conformational cycle, from outward-open through outward-occluded, fully occluded/intermediate, and inward-occluded to inward-open states. Structures are positioned according to their tandem-repeat (TR) angle, illustrating the progressive rearrangement of the N- and C-terminal helical bundles during alternating access. Representative structures shown are GLUT5 outward-open (PDB: 4YBQ), GLUT3 outward-occluded (PDB: 4ZWB), PfHT1 occluded (PDB: 6RW3), XylE inward-occluded (PDB: 4JA3), and GLUT5 inward-open (PDB: 4YB9)

Weighting the local clustering profile by evolutionary conservation sharpened these pre-existing signals rather than generating a different pattern. The TM6 hotspot became the dominant conservation-weighted cluster, and several mutation-enriched interhelical interfaces emerged, including TM1-TM6, TM2/3-TM4, and TM7-TM11. While the TM4 hotspot surrounding R131 lies within an interhelical N-domain region coupled to TM2 and TM3, the G199/G200 hotspot occupies TM6 near the TM3-TM6/TM1-facing scaffold interface and G286 lies in TM7a immediately preceding the broken TM7b extracellular-gating segment. These distinct structural environments suggested that recurrent variants could perturb the transport cycle through different local entry points, specially near conserved structural interfaces. An exploratory comparison of the strongest recurrent clusters in GLUT1, GLUT3, and GLUT5 (not shown) suggested that this organization may extend beyond GLUT5. Notably, TM6 is the strongest conservation-weighted hotspot in GLUT5 and has previously been identified as a determinant of accelerated-exchange behavior in other GLUT isoforms ^[22]^.

Prior functional data support the sensitivity of these regions. In GLUT1, TM6 is necessary and sufficient for trans-acceleration, with sequence determinants mapped to residues 191–195 and 202–204; importantly, transferring GLUT1 TM6 into GLUT4 reduced zero-trans kcat/Km by approximately 70%, illustrating that altered exchange kinetics can coexist with reduced overall transport efficiency ^[22]^. In GLUT5, engineered substitutions in the TM7/TM11 sector, including Y297N, P409R, and L428F, strongly impaired fructose uptake ^[16]^, whereas the outward-open structure places R407 in a conserved interbundle salt-bridge network with E151 and R97 ^[12]^. Thus, the cancer-associated clusters map to experimentally sensitive control regions, but previous mutagenesis does not predict how tumor-derived substitutions would affect transport.

### Intrinsic GLUT5 dynamics identify mechanically constrained and coupled mutation hotspots

To further understand which point mutations can alter GLUT5 stability, we explored its global motions by computing its ENM normal modes (NMs). Elastic-network normal-mode analysis was performed on the experimentally resolved outward-open (4YBQ) and inward-open (4YB9) structures using the ED-ENM model ^[27]^. To establish that the low-frequency motions were relevant to transport rather than generic collective fluctuations, the dominant modes were compared with the corresponding inward-outward transition vectors. Significantly, the dominant low-frequency modes showed substantial normalized overlap with the experimental transition vectors (∼60% for the inward-open→outward-open direction and ∼45% for the reverse direction), indicating that a major component of the rocker-switch motion is intrinsically encoded in the 3D elastic architecture of both GLUT5 end states.

We next asked whether the mutation-rich regions coincide with mechanically important elements of the intrinsic GLUT5 conformational landscape. Because these modes are aligned with the experimentally observed transport transition, we used their residue-fluctuation profiles to identify mechanically constrained positions along the transition. Local minima in the ENM fluctuations mark residues or short segments that remain comparatively rigid while neighboring regions undergo collective motion and therefore represent candidate hinges, anchors, or force-transmission points. When these minima were transferred directly onto the conservation-weighted mutation-clustering profile, several major cancer-associated hotspots occurred at or immediately adjacent to mechanically constrained positions, including the TM4 cluster surrounding R131, the TM6 hotspot encompassing G199/G200, and the TM7 region containing G286/G287 (Figure 2A-C).

Residue-residue correlations calculated from the first ten normal modes provided an additional view of the mechanical communication encoded in each end state. The inward-open structure displayed comparatively coherent dynamical blocks, with pronounced long-range coupling between TM3-6 and TM7-11, directly linking the structural regions that contain R131, G199/G200, and G286. By contrast, the outward-open structure showed a more distributed correlation pattern, including long-range coupling between TM2-3 and TM7-8, TM6-7 and TM9-10/12, and TM1-2 and TM9-10/12 (Supplementary Figure S2). These state-dependent correlation patterns provide a mechanical rationale for how spatially separated mutations could alter a shared conformational network.

### Conserved and coevolving interaction networks converge on the same mutation-rich regions

We next asked whether the mutation hotspots also coincide with interaction networks that are conserved across evolution or reorganized between transport states. Comparing the outward-open and inward-open GLUT5 structures and retaining highly conserved positions (ConSurf scores 8-9) revealed state-specific contact networks distributed across TM1, TM2, TM3, TM4, TM6, and the intracellular helical region (Supplementary Figure S1B). Several recurrent mutation clusters lie directly adjacent to these conserved state-sensitive sectors. In particular, the R131 hotspot occupies the same TM4 region as conserved state-dependent contacts, while the G199/G200 cluster overlaps the highly conserved TM6 sector around W191-P192-L194-T198.

An independent mutual-information analysis generated previously with MISTIC ^[28]^ provided a complementary evolutionary view. Inspection of the archived high-MI network showed that the R131/TM4, G199/G200/TM6, and G286/TM7 regions map within or adjacent to densely connected sectors rather than isolated evolutionary hotspots. The mutation-rich sectors are themselves interconnected directly or through nearby high-MI nodes, with additional long-range links to N-terminal and distal C-terminal regions, including the TM11 sector (Supplementary Figure S3). We interpret these MI relationships as evidence for shared evolutionary network context rather than proof that every highlighted residue pair forms a direct physical contact.

**Figure 2.**
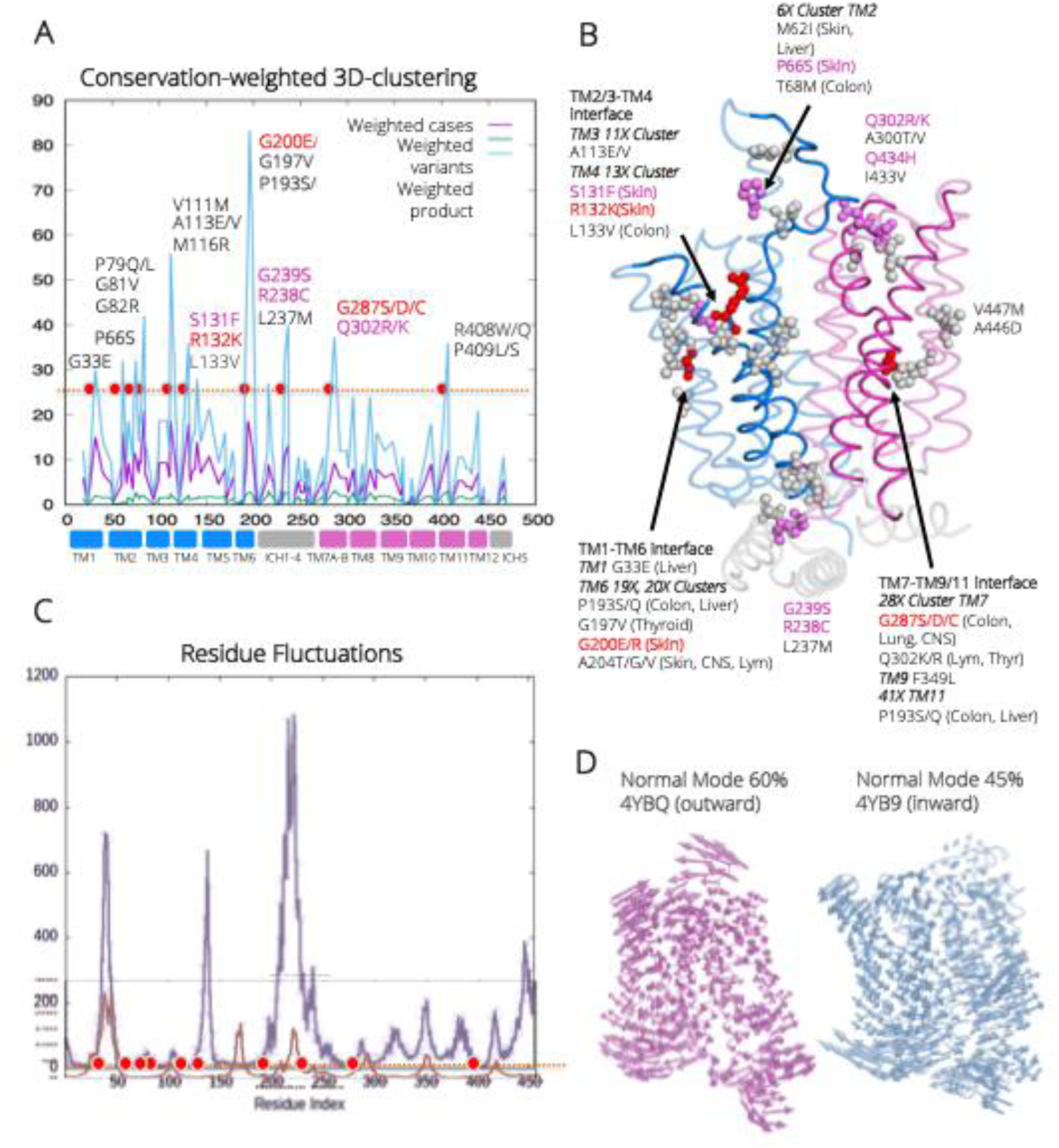
Cancer-associated GLUT5 mutations cluster in multiple transport-relevant structural interfaces that map to rigid hinges between transport-critical TMs. **(A)** COSMIC SLC2A5 mutations 3D-mutational clustering weighted by Consurf conservation score (top). Note how high frequency mutations tend to cluster around TM-TM interfaces involving transport-critical helices like TM1-TM6 (G200E/R), TM2/3-TM4(R132K) or TM7-TM9/11(G287S/D/C), overlapping with rigid positions (shown as red dots) according to ENM residue fluctuations (bottom). **(B)** Hotspot clusters mapped onto the GLUT5 structure at the TM2/3–TM4, TM1–TM6, and TM7–TM9/11 interfaces, annotated with substitutions, cluster sizes, and tumor type(s) and colored by frequency bins. The numbering and colors are consistent with previous graph, with N-terminal colored blue and C-terminal pink. Transmembrane helices that contribute most strongly to the gating motion (TM1, 4, 7 and 10) and concentrate the top mutation clusters are shown solid in color. **(C)** Residue fluctuations plot (purple: ENM residue-fluctuation profile, left axis; orange: conservation-weighted mutation-clustering score from (A), right axis) Mutations fall on these motion hinges (flexibility minima or rigid regions), which indicates they could perturb them. **(D)** Porcupine plot of the first ENM normal mode computed for the GLUT5 inward- and outward-open structures, showing normalized overlaps of up to ∼60% with the inward→outward transition and ∼45% with the reverse transition.

This organization is broadly consistent with the family-wide state-specific coevolution analysis of Mitrovic et al., which identified distributed sugar-porter contacts involving TM1-TM7b, TM3-TM6, TM2-TM11, and TM4-TM10 as important components of alternating access ^[29]^. Together, raw and conservation-weighted mutation clustering, transition-relevant ENM minima, state-dependent ENM correlations, conserved state-specific contacts, and independent coevolutionary information converged on the same broad structural sectors.

Several cancer-associated variants are particularly notable in this context. R408W/Q targets the human position corresponding to rat GLUT5 R407, a residue of the outward-state cytoplasmic salt-bridge latch ^[12]^, while P409S/L affects the immediately adjacent position at which the engineered P409R substitution strongly reduces fructose transport ^[16]^. R238C, located in the intracellular helical region, has also been independently highlighted as a human cancer-associated GLUT5 substitution in a recent cross-species study, although it was not functionally tested ^[30]^. These observations provide independent support that the broader mutation map contains functionally relevant sites.

Importantly, these recurrent SLC2A5 substitutions appear concentrated at a limited set of conserved, mechanically constrained and state-coupled interfaces rather than being evenly distributed across the transporter, raising the possibility that they could influence the fitness of tumor-cell populations. On the basis of these criteria, R131K, G199E, and G286S were selected for atomistic molecular-dynamics characterization. R131K represents the recurrent TM4 hotspot within a mechanically constrained N-domain interface; G199E represents the strongest TM6 mutation cluster and a mechanically coupled scaffold sector; and G286S probes TM7a immediately adjacent to the TM7b extracellular gate. Recent functional work further strengthens the mechanistic interpretation of the TM7 region. Ahn et al. identified TM7b as a key determinant of occluded-state formation; N293A abolished rat GLUT5 transport and severely reduced sugar-binding NMR signals, while substitutions along TM7b were generally poorly tolerated ^[31]^. G286/G287 therefore lies immediately upstream of a gating element whose perturbation can alter the coupling between substrate binding, occlusion, and productive translocation. The three substitutions therefore perturb structurally distinct positions while sharing a higher-order property: each lies at or near the intersection of cancer mutation clustering, evolutionary conservation, intrinsic mechanical constraint, and distributed interhelical coupling.

### MD simulations capture ligand and mutant-dependent conformational variability of GLUT5

The inward- and outward-open GLUT5 conformations (4YB9, 4YBQ) served as starting points for independent simulations of WT and the three mutants, in apo and fructose-bound conditions. Across all systems, the overall transporter fold remained stable, although the extent of structural deviation varied between replicas and conditions. The Cα RMSD distributions were largely confined to approximately 2–5 Å from the respective starting structures, in the range for inward-outward transitions. At the same time, the position and width of the RMSD distributions differed between WT and the mutants and between apo and fructose-bound simulations, with several systems displaying broadened or multimodal distributions. GLUT5 showed generally low Cα fluctuations across the transmembrane core, with most residues being around 2 Å RMSF; larger fluctuations were concentrated in terminal and loop regions and differed between the two starting conformations. In simulations started from the inward-open state, the most pronounced flexible region was located around residues 220–260, corresponding to the intracellular helical ICH1–ICH3 domains, with increased flexibility particularly around ICH1 in the mutants, consistent with reorganization of this region during intracellular gating. Among the mutants, G286S showed the largest deviation from WT flexibility. Simulations started from the outward-open state were more stable overall, with one notably flexible region around part of TM1 and the TM1–TM2 loop. Overall, the distinct RMSF profiles indicate state-dependent flexibility while preserving a comparatively stable transmembrane scaffold (Figure 3). In the RMSD distribution for apo inward-open simulations, WT sampled a dominant peak near 3.5 Å with a smaller population around 4.5–5 Å; upon fructose binding, this smaller population grew while the main peak diminished, shifting the overall distribution toward larger RMSD values. Compared with the WT, the apo inward-open mutants showed broader and often multimodal distributions, with R131K extending to markedly larger deviations, approaching 6 Å. Upon ligand binding, these broader distributions narrowed, most clearly recovering a WT-like bimodal shape in G286S, whereas R131K and G199E instead collapsed toward single, intermediate peaks. In the outward-open apo simulations, WT and most mutants remained close to a single, narrow peak near the starting structure, with the exception of G199E, which showed a flatter, bimodal distribution with populations near 2.5 and 3.5 Å, closer to inward-like values. Upon fructose binding, the WT outward-open peak split into two populations, with the additional population shifted to higher RMSD, whereas the mutant systems instead showed broader, less sharply peaked distributions at intermediate RMSD values relative to their apo counterparts. Overall, inward-open simulations show broader and higher RMSD distributions than outward-open simulations, consistent with greater conformational variability in the inward-facing state. Fructose binding modifies this heterogeneity in a state- and mutation-dependent manner, tending to narrow several inward-state distributions while producing broader or multimodal behavior in some outward-open systems; mutation-associated heterogeneity is most evident in the apo inward-open ensembles. Comparison of the corresponding apo and fructose-bound RMSF profiles further revealed ligand-dependent changes in local flexibility, which are shown in Supplementary Figure S4. Per-condition simulation lengths and per-replica RMSD values are summarized in Supplementary Table S1.

**Figure 3.**
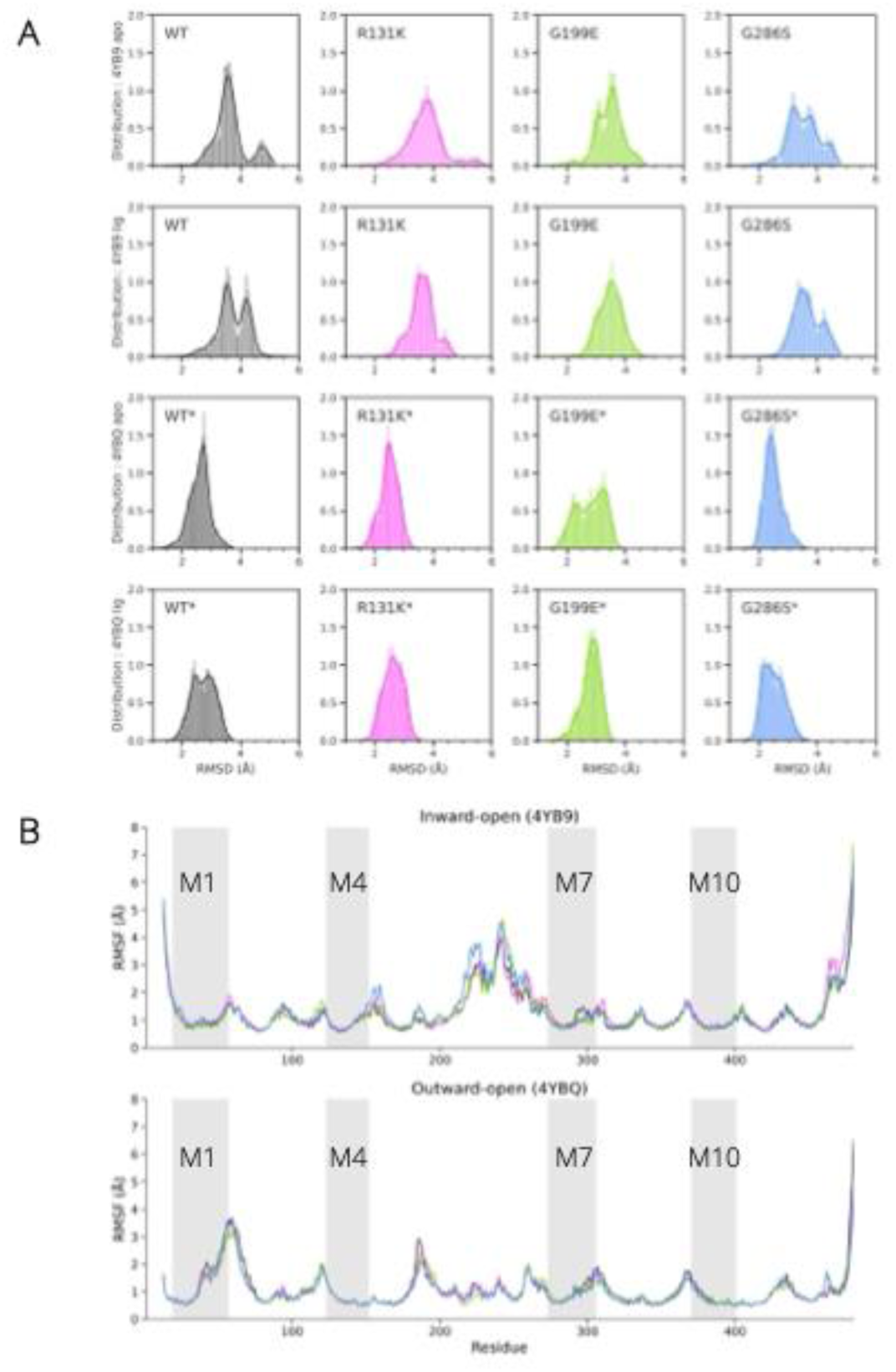
**(A).** Cα-RMSD distributions for WT, R131K, G199E, and G286S, computed over the full 1 μs trajectories. Rows correspond to the inward-open apo state (4YB9 apo), inward-open ligand-bound state (4YB9 lig), outward-open apo state (4YBQ apo), outward-open ligand-bound state (4YBQ lig). **(B)** Cα RMSF profiles for WT, R131K, G199E, and G286S, calculated over the full 1 μs MD trajectories. Rows correspond to simulations initiated from the inward-open (4YB9) and outward-open (4YBQ) states. Colours correspond to the conditions shown in panel A.

### Mutation-dependent reweighting along the experimental transport coordinate

Projection of the MD ensembles onto the experimentally defined PC1 transport coordinate revealed clear state-, mutation-, and ligand-dependent differences in conformational sampling (Figure 4). Systems initiated from the inward-open 4YB9 structure generally remained within the inward-facing region but sampled a broader range of intermediate conformations than outward-started systems, consistent with their larger RMSD distributions. Simulations initiated from the outward-open 4YBQ structure remained predominantly outward-facing and did not complete a transition to the inward-open state on the unbiased simulation timescale. Nevertheless, the ensemble-level trend was a mutation-associated reweighting toward more inward-like PC1 values: outward-started mutant ensembles were generally displaced from the outward-open reference in the inward direction, whereas inward-started mutant ensembles remained further toward the inward-facing side of the coordinate than WT. The magnitude of this effect varied among mutations and ligand conditions, and individual exceptions were present, indicating population reweighting rather than a uniform transition of every mutant trajectory. No complete inward-outward transition was observed, in contrast to enhanced-sampling studies that reconstruct the full GLUT5 cycle ^[15, 29]^. The full PC1/PC2 projections are provided in Supplementary Figure S5 and the time-resolved projection of GLUT5 MD trajectories in Supplementary Figure S6.

**Figure 4.**
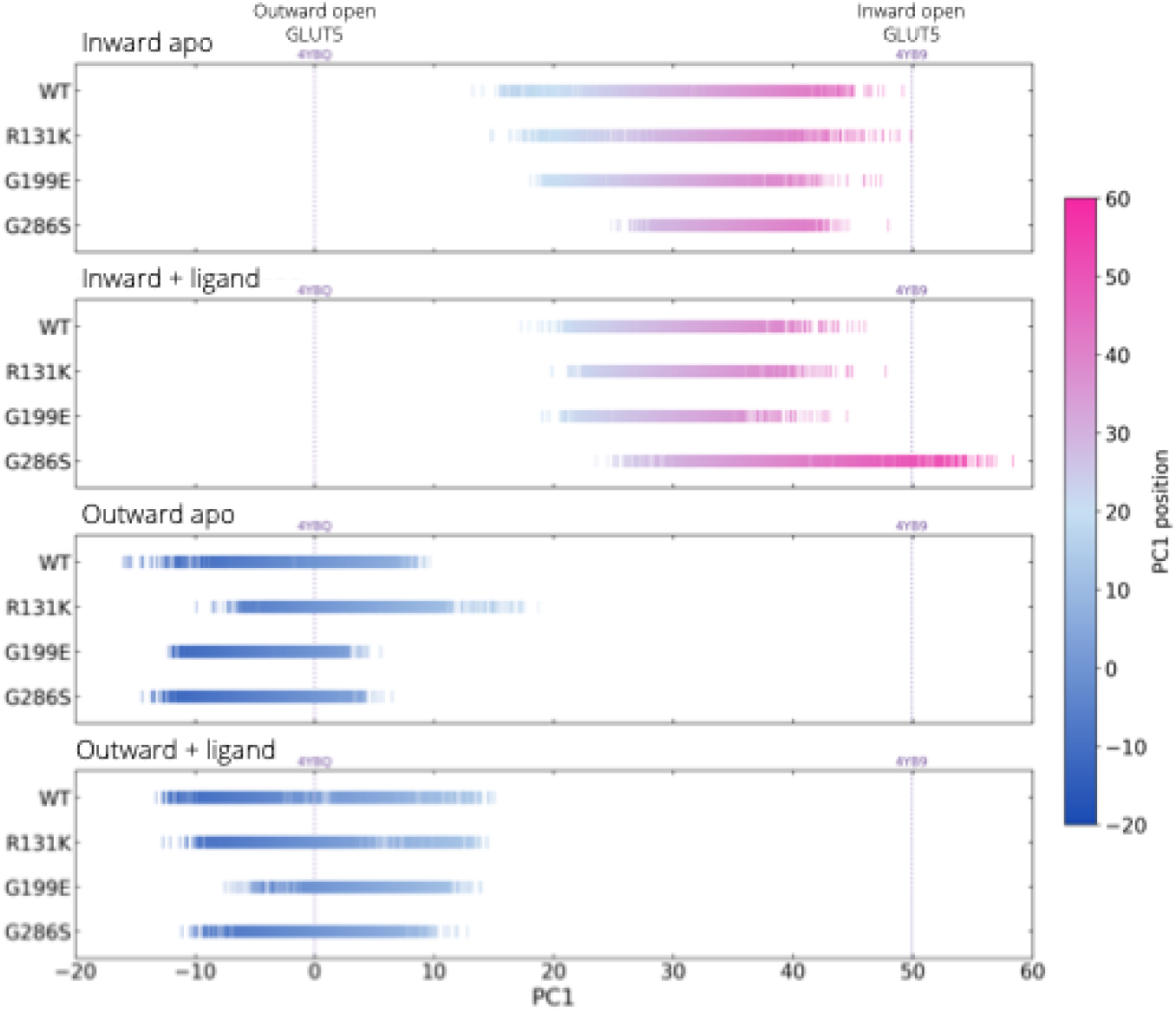
Projection of GLUT5 MD trajectories onto the first principal component (PC1) of the PCA conformational space. For each condition, four independent 1 μs MD replicas were projected onto PC1. Panels correspond to the inward-open apo, inward-open ligand-bound, outward-open apo, and outward-open ligand-bound simulations, respectively. Within each panel, rows represent WT, R131K, G199E, and G286S. Each vertical line represents a sampled MD frame, colored according to its PC1 position, from blue (lower PC1 values) to pink (higher PC1 values). The vertical dotted lines indicate the reference PC1 positions of the outward-open (4YBQ) and inward-open (4YB9) experimental structures.

### Gating dynamics and TM7 bending

We further explored the conformational differences above by examining gating dynamics directly. Ligand-bound systems generally showed more uniform gate-distance distributions than the apo systems. Simulations initiated from the outward-open state largely retained the characteristic outward-open gating pattern: the intracellular gate remained close to the closed-state reference, while the extracellular gate stayed open and, in most cases, opened even further than in the experimental structure — consistent with these systems remaining stabilized in an outward-open conformation while sampling even more open states. Inward-open simulations were consistent with the PCA projections above, with most systems shifting away from the crystallographic endpoint through partial opening of the extracellular gate accompanied by partial closure of the intracellular gate. Mutation-dependent effects were most apparent in the ligand-bound systems: G199E showed increased heterogeneity of the intracellular gate toward more open conformations in the outward-open state (a feature not seen in the other conditions), whereas G286S promoted opening of the intracellular gate in the inward-open background (Figure 5 A-B).’

**Figure 5.**
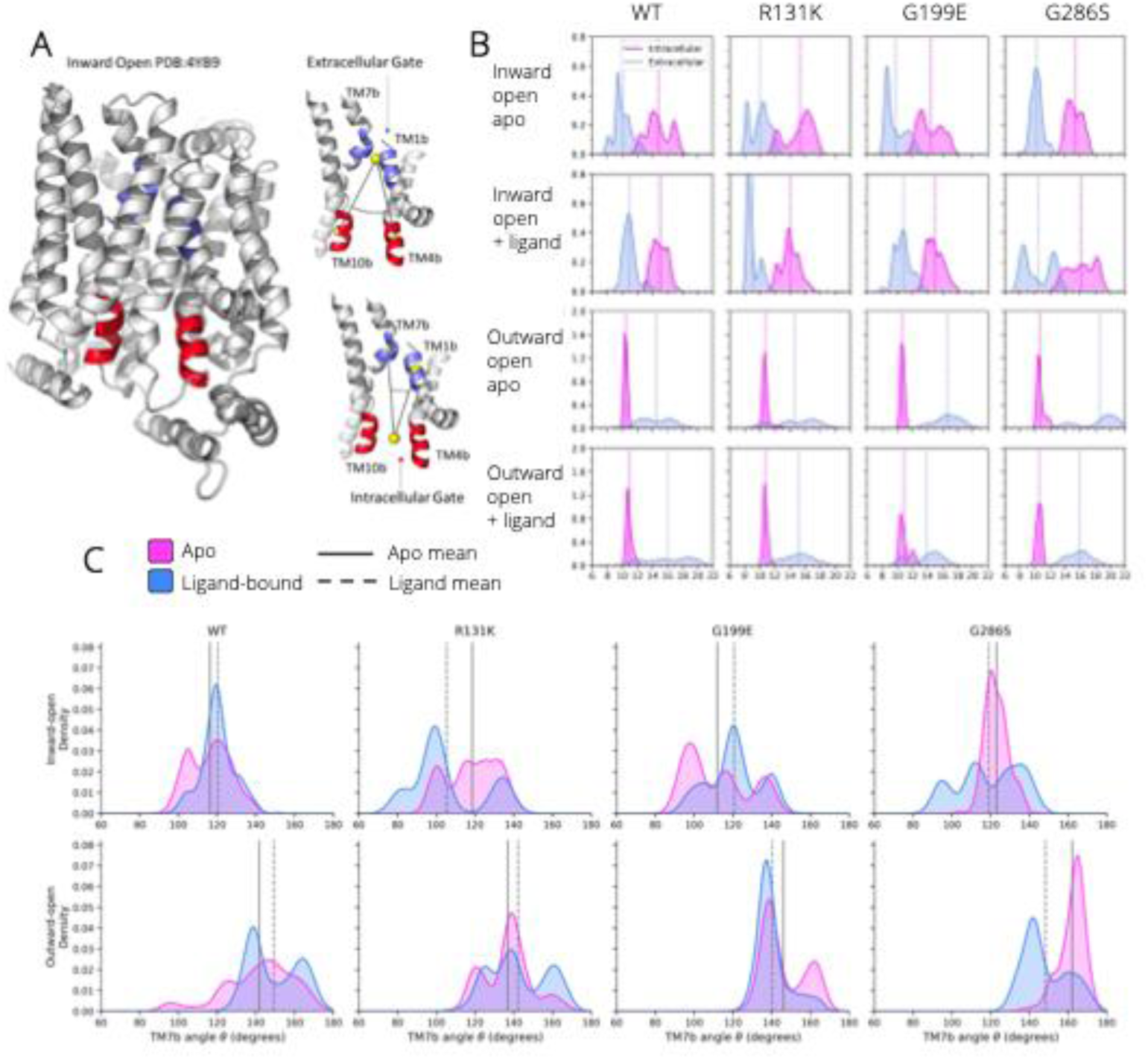
**(A)** Structural overview of the inward-open GLUT5 structure (PDB: 4YB9), highlighting the regions used to define the extracellular and intracellular gates. The extracellular gate is represented by TM1b and TM7b, and the intracellular gate is represented by TM4b and TM10b. **(B).** Intracellular (IG) and extracellular (EG) gate-distance distributions for WT, R131K, G199E, and G286S GLUT5 simulations. Rows correspond to the inward-open apo, inward-open ligand-bound, outward-open apo, and outward-open ligand-bound conditions, while columns correspond to WT, R131K, G199E, and G286S. Intracellular- and extracellular-gate distance distributions are shown in magenta and blue, respectively. Dashed vertical lines indicate the corresponding gate distances in the starting experimental structures, 4YB9 for the inward-open state and 4YBQ for the outward-open state. **(C)** Distribution of the TM7b bending angle (θ). Four independent 1 μs MD replicas were combined for each condition. Rows correspond to simulations initiated from the inward-open (4YB9) and outward-open (4YBQ) states, while columns correspond to WT, R131K, G199E, and G286S. Apo and ligand-bound simulations are shown in magenta and blue, respectively. Solid and dashed vertical lines indicate the corresponding mean TM7b angles.

TM7 bending showed pronounced heterogeneity across replicas and was strongly dependent on both the conformational background and mutation state. Structural studies suggest that TM7 bending is closely linked to opening and closure of the extracellular gate, formed by the TM1b and TM7b half-helices. In the outward-open state, TM7 is relatively straight (angles typically above ∼130°); as the transporter progresses toward more occluded and inward-facing conformations, TM7 becomes increasingly bent, with the angle decreasing toward ∼120° and, in more strongly closed conformations, approaching ∼90°. Our results were consistent with this pattern: the outward-open state generally sampled larger TM7/TM7b angles (∼140–170°), whereas the inward-open state showed stronger bending (∼100–140°). All three mutants broadly retained this relationship between TM7 bending and the global conformational state, although individual replicas showed more persistent, strongly bent conformations, particularly for R131K and G286S, with angles reaching as low as ∼78° in some cases — consistent with pronounced closure of the extracellular gate and a local shift toward a more inward-like gating geometry (Figure 5C). Replica-resolved TM7 bending time series are provided in Supplementary Figures S7-S8.

### Mutations remodel the central channel and pocket geometry

The mutation-dependent changes in gating and TM7 bending were accompanied by changes in the size and conformational heterogeneity of the central cavity. Restricting pocket detection to the internal channel region, ligand binding generally expanded the central cavity in WT, and the inward-open state showed a larger channel volume than the outward-open state overall — likely reflecting differences in cavity geometry between the two conformational states. Several outward-open mutant systems sampled larger cavity volumes than outward-open WT, shifting toward values more typical of the inward-open state; although this does not by itself indicate a full conformational transition, it suggests that outward-open mutant systems sample cavity volumes more characteristic of the inward-open state. R131K was a partial exception to the general ligand-expansion trend, showing a slight pocket-volume decrease upon fructose binding in both starting states, which parallels its unusually strong and persistent ligand coordination described below (Figure 6). Channel geometry was further characterized using HOLE analysis to assess variations in the pore-radius profile along the permeation pathway, with the corresponding results presented in Supplementary Figure S9. Summary values for RMSD, TM7 bending, gate distances, and pocket volume are provided in Supplementary Table S4.

**Figure 6.**
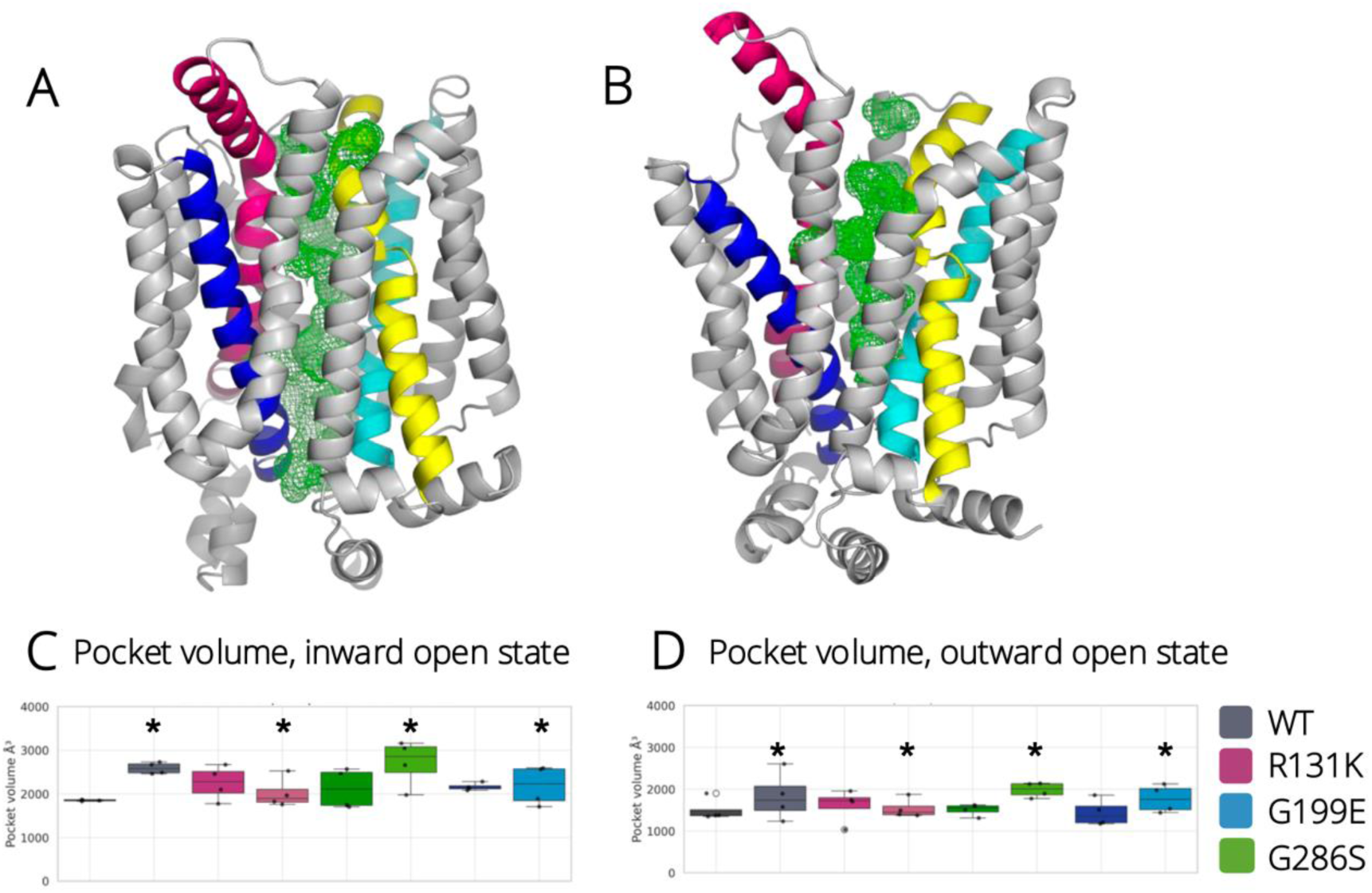
**(A–B)** Structural representation of the central pocket in simulations initiated from the inward-open 4YB9 **(A)** and outward-open 4YBQ **(B)** states. The detected pocket is shown as a green mesh. Helices are colored as follows: TM1, magenta; TM4, blue; TM7, yellow; and TM10, cyan. **(C–D)** Central-pocket volume distributions for WT, R131K, G199E, and G286S in the inward-open **(C)** and outward-open **(D)** simulations. Boxplots summarize values from four independent 1 μs MD replicas for each condition. Colors indicate the corresponding WT and mutant systems, and asterisks indicate ligand-bound simulations.

### Fructose coordination differs between conformational states and is strengthened by mutation

Because the mutations altered the position and retention of fructose within the transporter, we next examined how they affected direct hydrogen-bond coordination within the central binding region. The analysis recovered several residues previously implicated in substrate recognition and binding, including 31, 166, 287–288, 386, 391, and 418, supporting that the simulations reproduced the expected fructose-binding environment (Figure 7A). At the same time, the coordination pattern differed clearly between the inward- and outward-open states, indicating that fructose is not held by a fixed interaction network throughout the transport cycle.

**Figure 7.**
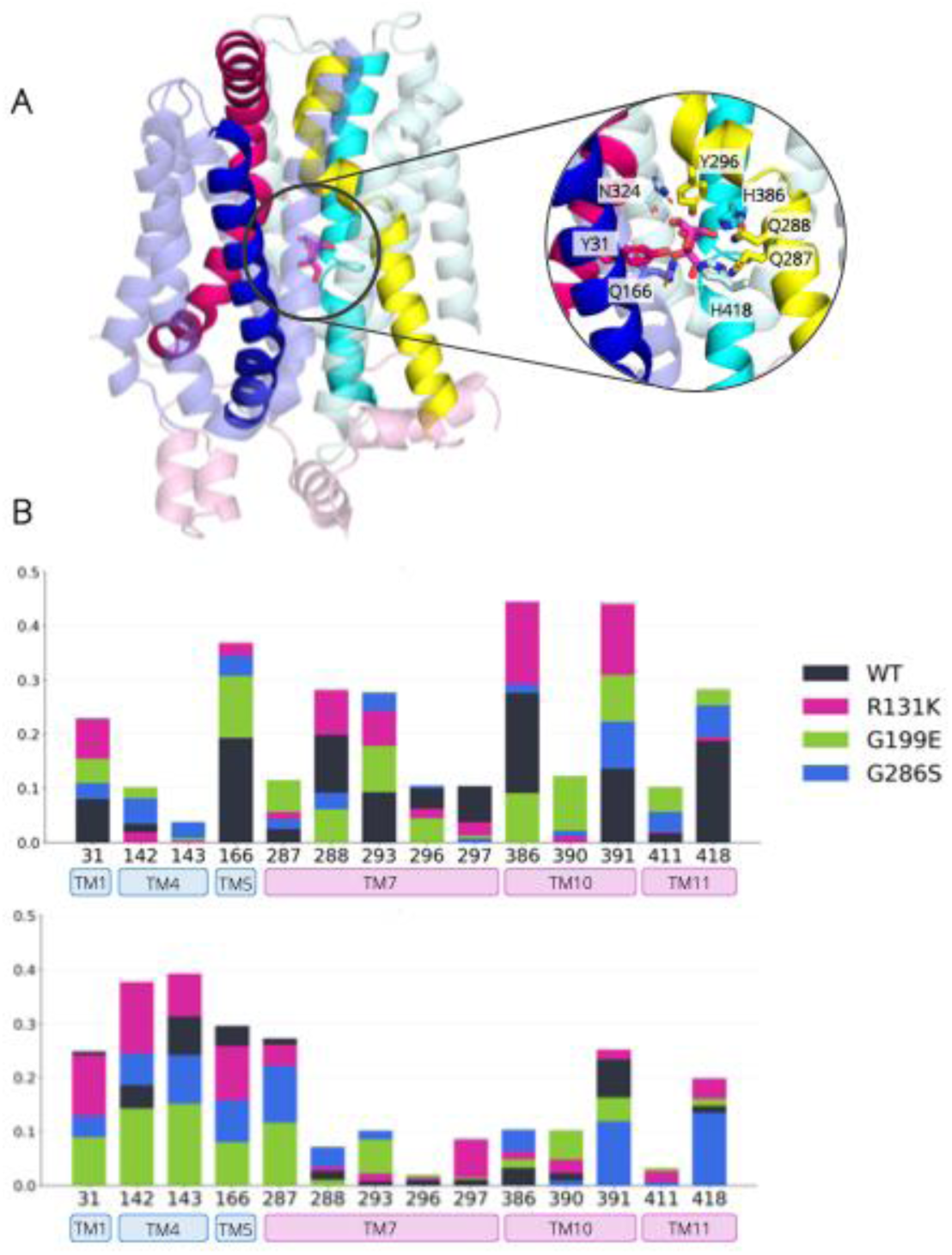
**(A)** Structural representation of the GLUT5 substrate-binding pocket, with β-D-fructose shown in the central cavity and residues involved in substrate coordination highlighted and labeled. The enlarged view shows the local arrangement of key binding-site residues surrounding fructose. Helices are colored as follows: TM1, magenta; TM4, blue; TM7, yellow; and TM10, cyan. **(B)** Fructose–protein hydrogen-bond contact fractions calculated from ligand-bound frames for WT, R131K, G199E, and G286S and mapped onto the GLUT5 transmembrane topology. The upper and lower panels correspond to simulations initiated from the inward-open (4YB9) and outward-open (4YBQ) states, respectively. Colored bars represent the hydrogen-bond contact fractions for each system, with residue positions indicated above the corresponding contacts. The transmembrane helices and intracellular helices are indicated along the horizontal axis. Literature-reported substrate-binding residues are listed on the right for comparison.

In the inward-open state, fructose was coordinated by a broader set of residues, with particularly strong interactions involving Tyr31, Gln166, Gln288, Asn293, His386, Ser391, and His418 — strongest at His386, Ser391, and Gln166. In contrast, the outward-open state showed a different coordination pattern, with strong contacts involving Tyr31, Ser142, Ser143, Gln166, Gln287, and His418, while the contribution of His386 and Ser391 was considerably reduced. This state-dependent redistribution of hydrogen bonds is consistent with fructose movement through the central cavity and the accompanying rearrangement of helices between outward- and inward-facing conformations.

The mutations further changed the fructose coordination network in distinct ways. R131K showed the broadest and most persistent set of hydrogen-bond contacts, indicating the strongest fructose coordination and consistent with the increased ligand retention described above. G199E and G286S also showed increased fructose coordination relative to WT. Overall, the mutations appear to strengthen ligand interactions within the binding pocket, with the largest effect observed for R131K (Figure 7B).

### Fructose position and translocation

Because the mutations altered both the gating geometry and the properties of the central cavity, we next examined the position of fructose within the transporter along the membrane-normal (z) axis across individual replicas. We therefore monitored the position of fructose within the GLUT5 cavity across the four independent replicas for each condition (Figure 8). In all systems, fructose was positioned within the known pocket and coordinated by the expected pocket residues.

**Figure 8.**
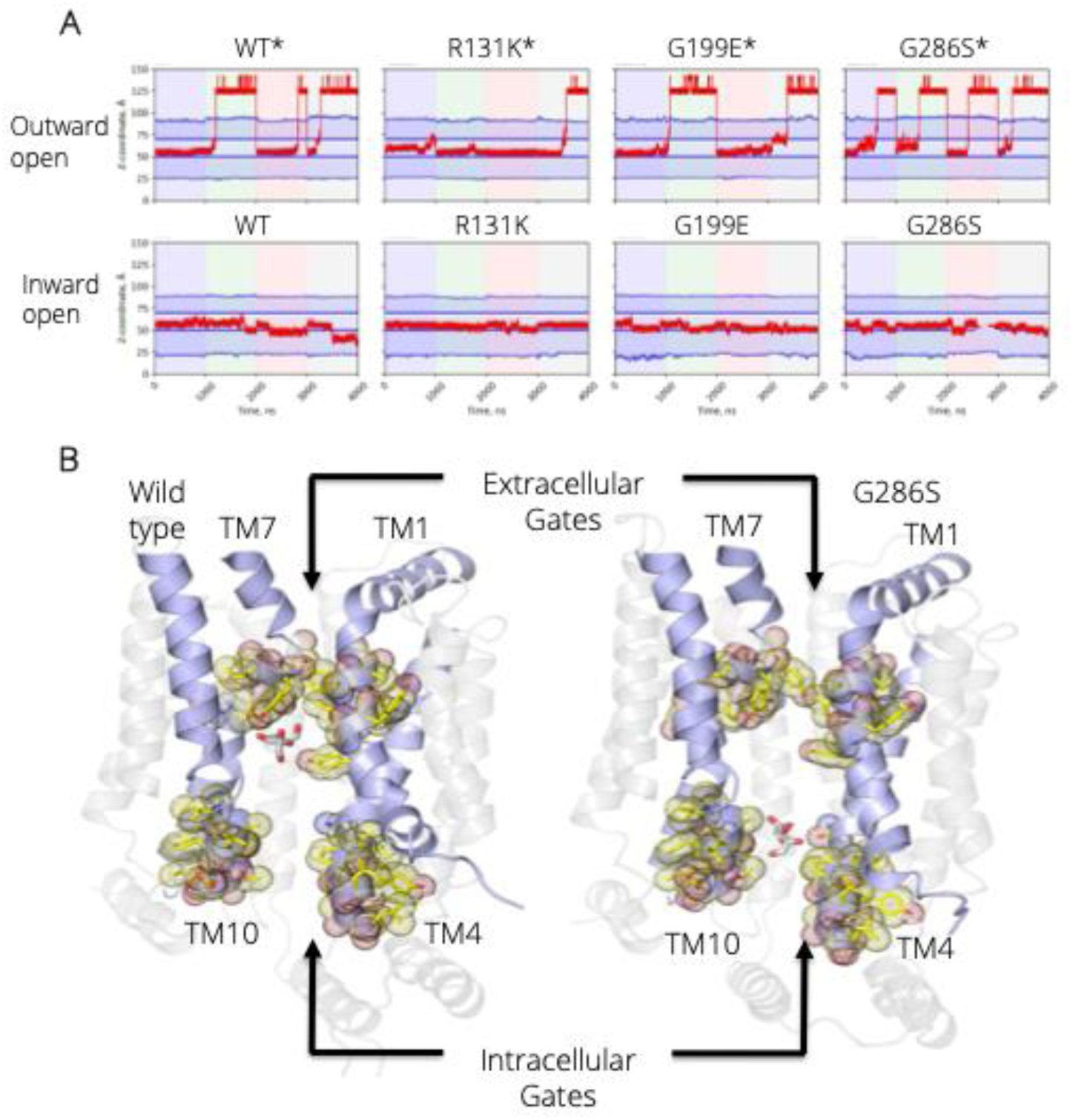
**(A)** Position of β-D-fructose within the GLUT5 cavity for WT, R131K, G199E, and G286S. Data from the four independent replicas are shown together for each condition. The upper row shows simulations initiated from the outward-open state, and the lower row shows simulations initiated from the inward-open state. Red traces indicate the position of fructose within the transporter over time. Blue lines outline the approximate protein boundaries, while the inner blue lines delimit the central binding pocket corresponding to the initial fructose-binding region. **(B)** Representative structural snapshots illustrating distinct fructose positions observed in WT and G286S simulations. Fructose is shown at different locations within the central cavity relative to TM1, TM4, TM7, and TM10 and to the extracellular and intracellular gates.

In the outward-open simulations, however, the ligand tended to escape through the extracellular gate, showing that occupancy of the coordinating pocket alone is not sufficient for a successful transport event. Clear differences in fructose behavior were nonetheless observed between conditions: WT showed repeated movement of fructose out of the central binding region, whereas the mutants generally retained the ligand for longer. This effect was strongest for R131K, where fructose remained within the transporter in almost all replicas, while G199E showed fewer escape events than WT; fructose also escaped from G286S, although these events generally occurred later than in WT. In the inward-open simulations, fructose in the mutant systems tended to occupy slightly lower positions along the transport axis than in WT, placing it closer to the intracellular side of the cavity. The corresponding fructose SASA time series are shown in Supplementary Figure S10.

One WT inward-open replica was a notable exception, showing a much larger downward displacement consistent with an almost complete translocation event — fructose was tracked moving through a sequence of coordinating contacts (approximately Asn324 → Gln288 → Gln166, then Gln287 → His418, consistent with the residues identified in the coordination analysis below) toward the intracellular side, without a correspondingly large shift in that replica’s aggregate RMSD or PC1/PC2 position. This indicates that local translocation of the ligand through the binding site can occur without requiring the global rocker-switch transition to complete, and that our two readouts (global PCA/RMSD vs. local ligand position) capture complementary aspects of the transport process (Figure 9).

**Figure 9.**
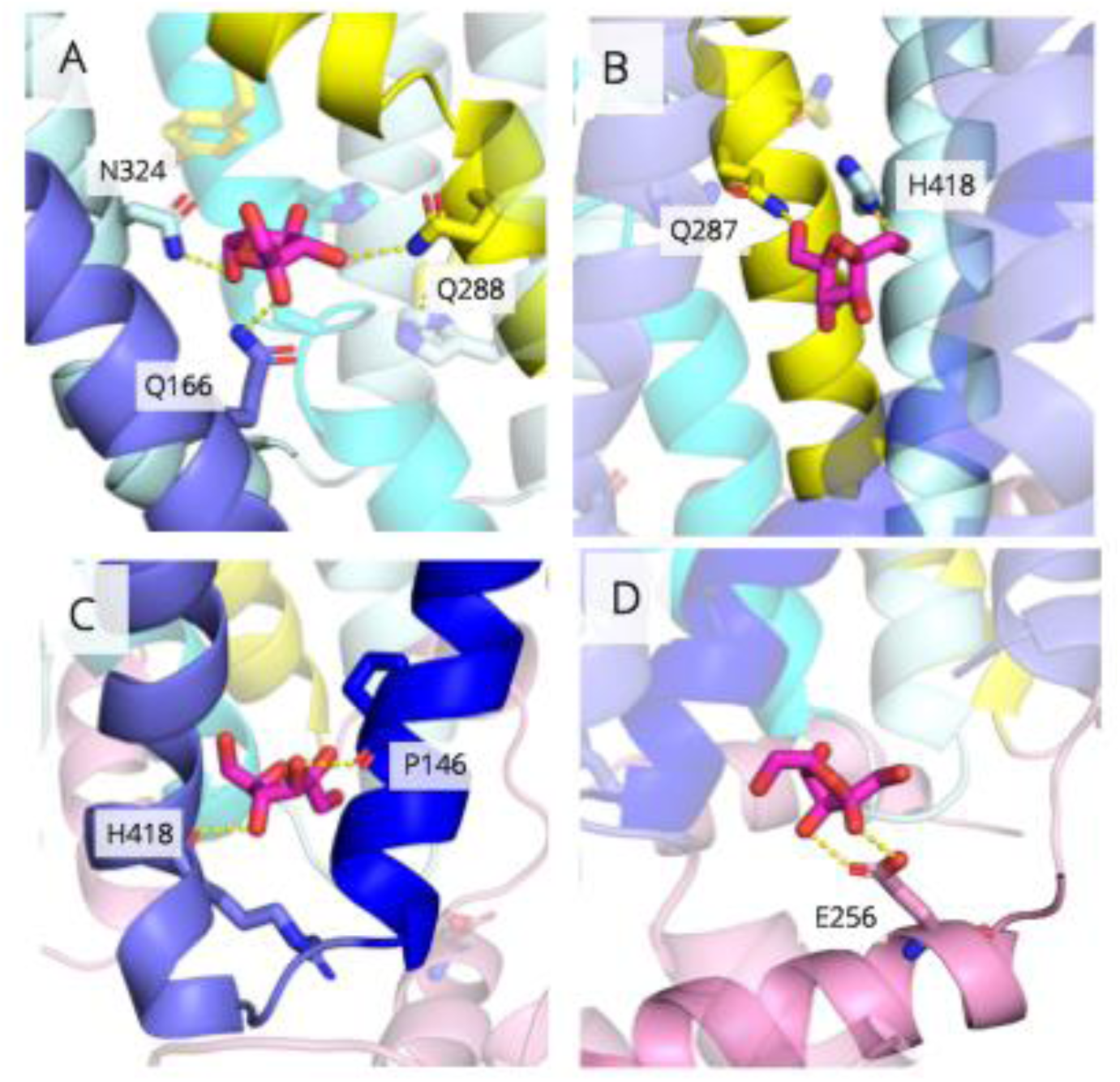
Representative snapshots of the single fructose translocation event observed in replica 4 of the WT inward-open GLUT5 simulation initiated from the 4YB9 structure. **(A-D)** Sequential conformations illustrate the movement of β-D-fructose through the central cavity toward the intracellular side. During the early and intermediate stages of the translocation event, fructose forms coordinating contacts with Asn324, Gln288, and Gln166 **(A)**, followed by Gln287 and His418 (**B)**. Later stages show transient contacts with His418 and Pro146 **(C)** and Glu256 **(D)**. Fructose is shown in magenta, interacting residues are highlighted and labeled, and yellow dashed lines indicate possible hydrogen-bond contacts in the selected snapshots.

### Fructose binding reduces solvent exposure of the binding pocket

To further examine how fructose binding changes the local environment of the central cavity, we calculated the SASA of selected binding-site residues. Higher SASA indicates a residue remains more exposed to solvent (less buried by neighboring residues or by fructose), whereas lower SASA reflects increased shielding within the pocket. To separate direct ligand shielding from ligand-associated structural rearrangements, SASA was compared between apo simulations, ligand-bound simulations with fructose computationally removed, and the same ligand-bound structures with fructose present.

Fructose binding reduced solvent exposure for several residues also identified in the hydrogen-bond analysis, particularly around Gln166, Gln287–Asn293, Ser391, and His418, although the extent of burial differed between conformational states and mutants. As with the hydrogen-bond results, R131K showed the broadest increase in residue burial, especially in the inward-open state, with reduced SASA across a large part of the binding cavity — consistent with its more persistent hydrogen-bond network and stronger ligand retention. G199E and G286S produced more localized changes, affecting different subsets of residues rather than uniformly decreasing SASA throughout the pocket. Outward-open systems generally contained several highly exposed residues, including positions Gln166, Asn293 and Tyr296, indicating that these residues remained relatively solvent-accessible and less packed within the cavity. Comparisons between the apo and ligand-removed conditions further showed that some of the SASA differences resulted from ligand-associated rearrangement of the pocket itself, whereas the additional decrease observed when fructose was present reflected direct shielding by the ligand (Figure 10). The SASA analysis supports the hydrogen-bond results and shows that mutations alter not only which residues coordinate fructose, but also how deeply individual binding-site residues become buried within the ligand-associated cavity.

**Figure 10.**
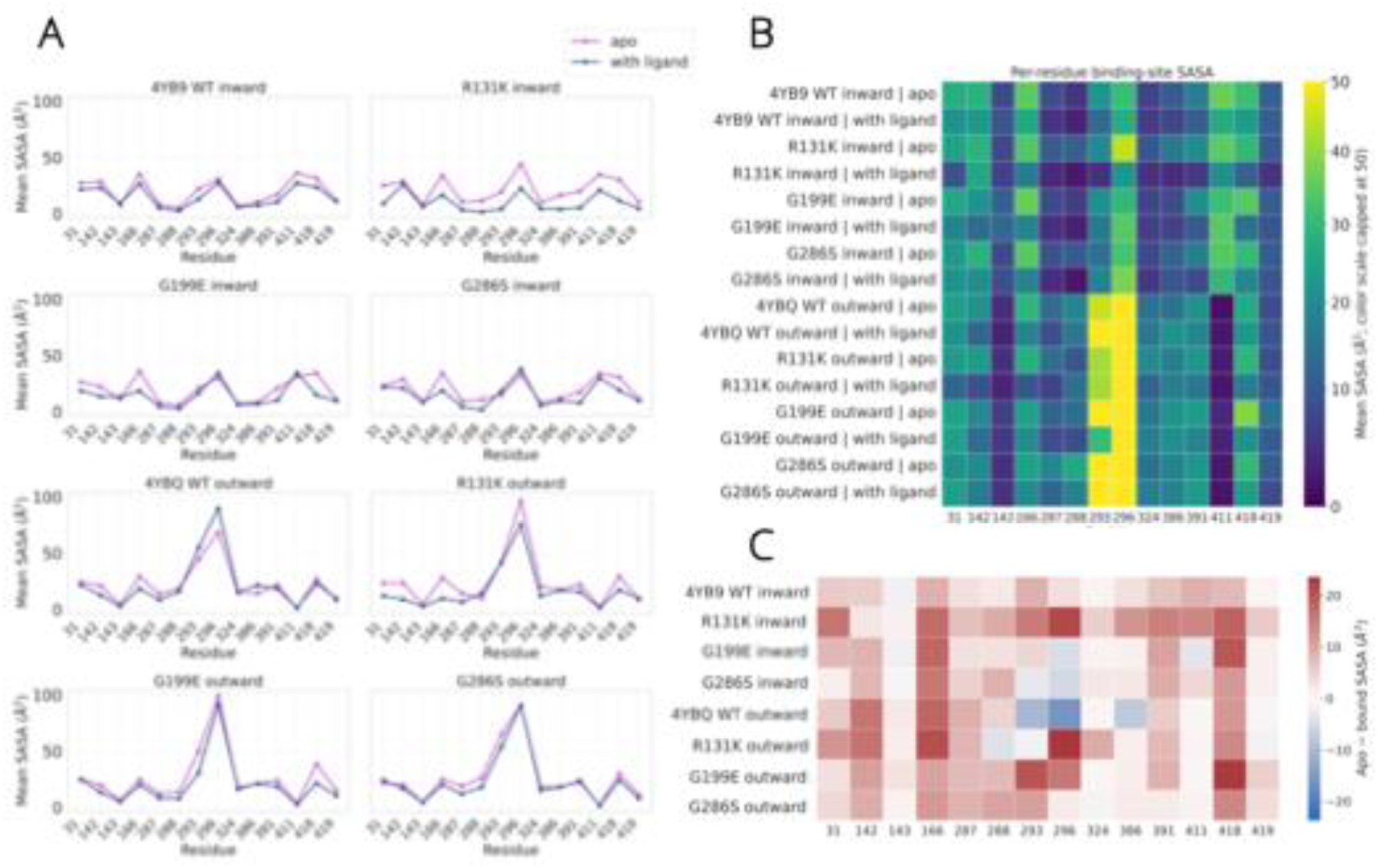
**(A)** Per-residue solvent-accessible surface area (SASA) of selected GLUT5 binding-site residues for WT, R131K, G199E, and G286S simulations initiated from the inward-open (4YB9) and outward-open (4YBQ) states. Apo and ligand-bound conditions are shown separately for each system, allowing comparison of residue accessibility upon fructose binding. **(B)** Heatmap of the mean per-residue binding-site SASA for apo and ligand-bound simulations, showing the absolute solvent accessibility of each selected residue across the different systems and conformational states. **(C)** Heatmap showing the ligand-induced change in solvent accessibility of the selected binding-site residues, calculated as the difference between the apo and ligand-bound SASA values. Positive values indicate that a residue becomes less solvent-exposed upon fructose binding, consistent with greater burial and/or direct shielding by the ligand, whereas negative values indicate increased solvent exposure in the ligand-bound state.

### A gating-coupled fructose contact: the Tyr296–His386 interaction

We also examined the Tyr296–His386 hydrogen bond to further investigate coupling between fructose coordination and local gating. This interaction was proposed by McComas et al. to connect the TM7b gating region with the fructose-binding site^[15]^. The interaction was generally weak in apo simulations but increased in selected ligand-bound systems, with the highest occupancies observed for inward-open G286S (∼20%), inward-open WT (∼13%), and outward-open G199E (∼10%). The increased interaction in inward-open G286S is consistent with the pronounced TM7 bending observed for this mutant, while its formation in outward-open G199E suggests that local TM7b–TM10 rearrangements can occur without a full global conformational transition. The lower occupancy observed for R131K may reflect a different mechanism, in which its stronger overall ligand-coordination network reduces the importance of the Tyr296–His386 contact for fructose stabilization specifically (Figure 11). Overall, this interaction appears to be ligand- and mutation-dependent and may contribute to coupling substrate coordination with extracellular gating.

**Figure 11.**
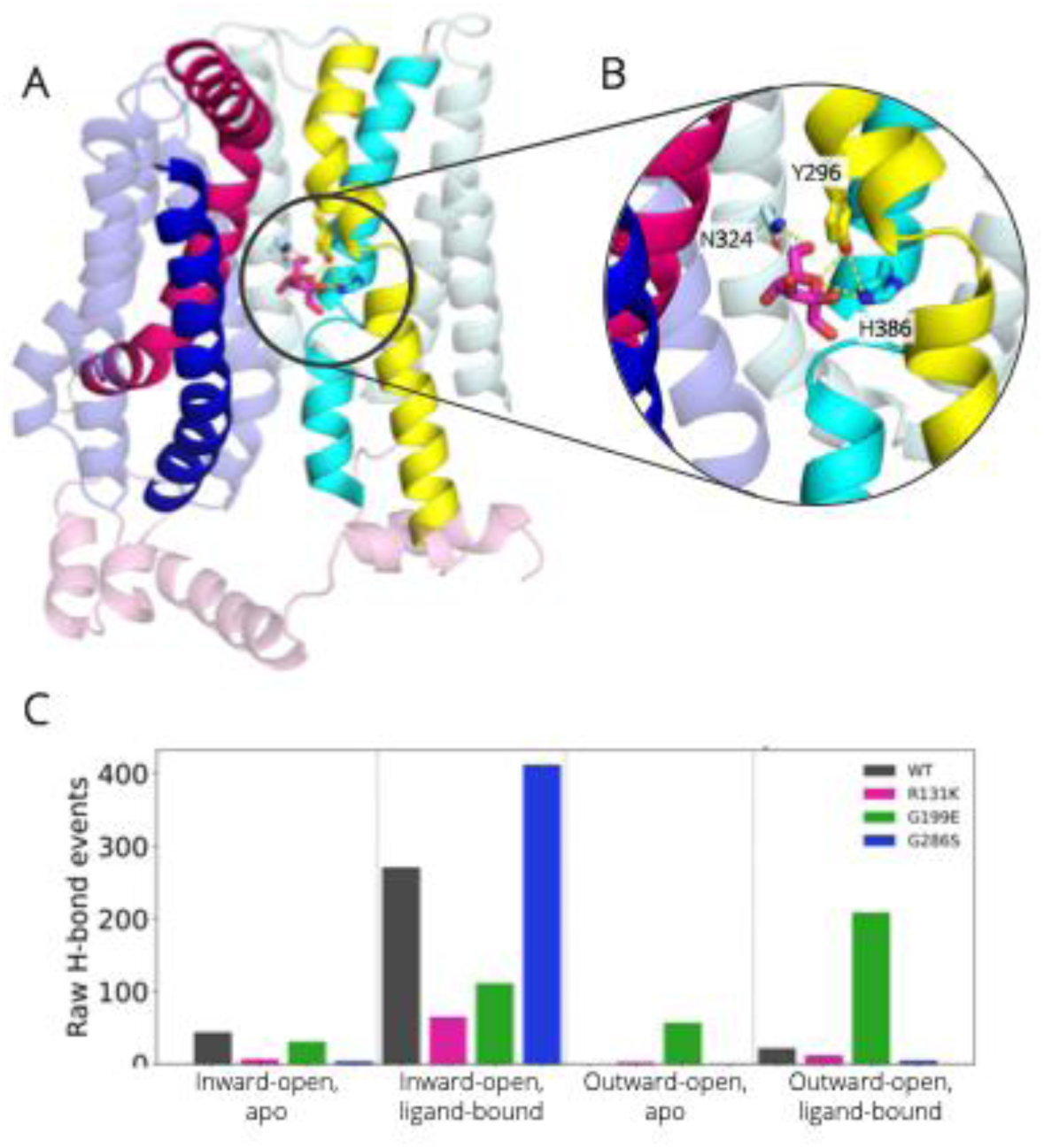
**(A–B)** Structural representation of the GLUT5 binding pocket highlighting the interaction network involving β-D-fructose and residues Asn324, Tyr296, and His386. Fructose is shown in magenta, interacting residues are shown as sticks and labeled, and yellow dashed lines indicate possible hydrogen-bond contacts. **(C)** Number of raw hydrogen-bond events between Tyr296 and His386 in WT, R131K, G199E, and G286S simulations. Counts are shown separately for inward-open apo, inward-open ligand-bound, outward-open apo, and outward-open ligand-bound conditions. Raw counts are shown for visualization, whereas the frame-normalized occupancies discussed in the text account for the number of analyzed frames. Colors indicate the corresponding WT and mutant systems.

## Conclusions

A structure-based analysis of cancer-associated GLUT5 variation, integrating raw and conservation-weighted three-dimensional clustering with transition-relevant elastic-network modes, residue-correlation networks, conserved state-specific contacts, and coevolutionary context, identified R131K, G199E, and G286S as representative variants at mechanically and evolutionarily connected regions of the transporter. To our knowledge, this is the first systematic analysis of uncharacterized cancer-associated missense mutations in a GLUT-family transporter that links their spatial organization to intrinsic conformational mechanics and subsequent atomistic behavior.

Long-timescale, replicated molecular-dynamics simulations revealed marked state-dependent differences in GLUT5 dynamics, with greater conformational variability in inward-facing than outward-facing ensembles and mutation-dependent changes that collectively favored inward-like conformations. These changes were accompanied by remodeling of gate dynamics, TM7 bending, and central-pocket/channel geometry, together with stronger and more persistent fructose coordination in the mutant systems. The effect was particularly pronounced for R131K, which combined the broadest hydrogen-bonding network with increased burial of binding-site residues and near-complete suppression of fructose escape from outward-open simulations. A single WT replica additionally captured a near-complete inward movement of fructose through a sequential hand-off between binding-site residues, indicating that substantial ligand displacement through the central cavity can occur through local rearrangements without a comparably large displacement along the global rocker-switch coordinate.

Together, these observations support a model in which structurally distinct cancer-associated GLUT5 mutations converge on a related conformational phenotype—enhanced fructose capture and retention—through multiple, partially overlapping mechanisms involving gating, pocket geometry, conformational coupling, and direct substrate coordination. The magnitude of this convergence was not uniform across mutants, however: R131K showed the most consistent and pronounced signal across nearly every readout (hydrogen-bonding, pocket burial, and escape suppression), whereas G199E and G286S reached the same directional phenotype through more modest and mechanistically distinct contributions – indicating that “convergence” here reflects a shared directional trend rather than three equivalent phenotypic copies. We use “fructose trap” here as a biophysical description of substrate retention rather than as evidence of increased net transport. Stabilization of fructose-bound inward or occluded conformations could increase effective substrate capture or reduce fructose dissociation, but excessive stabilization could also slow the return step of the transport cycle and reduce turnover. The present simulations therefore point to an affinity–turnover trade-off rather than a simple gain-of-function interpretation.

Recent reviews of GLUT5 and fructose metabolism in cancer emphasize a recurring biological context in which SLC2A5 upregulation and enhanced fructose utilization can support tumor-cell metabolic adaptation, particularly under nutrient-limited conditions^[10, 32, 33]^. GLUT transporters are consequently being explored as metabolic vulnerabilities, and GLUT5 itself has been targeted with selective inhibitors of fructose uptake ^[3]^. This context is naturally viewed through an ecological model of cancer, in which heterogeneous cell populations continue to adapt to changing nutrient, stromal, immune and treatment environments during growth and dissemination. Continued fitness can therefore depend on adaptations in nutrient acquisition, metabolism, membrane transport, stress tolerance and interactions with the surrounding tissue. A fructose transporter whose abundance and substrate use are already linked to tumor metabolism is thus a plausible target for adaptive functional modulation. Crucially, the hypothesis of phenotypic convergence is not generated by the molecular-dynamics simulations alone. The cancer-associated mutations already display a nonuniform structural distribution, with recurrent hotspots concentrated at conserved and mechanically sensitive regions of GLUT5. The simulations then provide a potential mechanistic explanation for this pattern: R131K, G199E and G286S were selected from three spatially distinct mutation-rich regions and perturb different local interaction networks, yet all produce a related higher-order phenotype characterized by reweighting toward more inward-like conformations and unusually persistent fructose coordination and retention. The recurrence of a similar transporter phenotype from distinct structural routes is therefore consistent with the possibility of phenotypic selection. The relevant adaptation need not be faster transport: stronger substrate capture or slower dissociation may coexist with reduced turnover, and the net cellular consequence may depend on transporter abundance and extracellular fructose availability. Direct measurements of transport kinetics, ligand off-rates, Km/Vmax and cellular fructose utilization will be required to establish how this substrate-retaining phenotype affects tumor-cell fitness.

This interpretation fits also a broader principle that we have termed conformational convergence. EGFR provides the clearest precedent: highly heterogeneous cancer mutations acting at different structural sites can converge on related activation-associated allosteric states or disable a shared autoinhibitory conformational constraint ^[23]^. ^In GlyR^, our previous analysis similarly found that spatially distinct tumor-associated TM1/TM2 mutations converged on related perturbations of gating, pore geometry, permeability and desensitization, with opening-biased pore sampling consistent with functional phenotypes known for hyperekplexia mutations in the same region ^[24]^. Notably, in both EGFR and GlyR the recurrent cancer-associated substitutions also mapped onto ENM-derived mechanically constrained hinge positions rather than being randomly distributed across the structure – the same spatial coincidence between mutation hotspots and intrinsic dynamical hinges reported here for GLUT5 (Figure 2C) – suggesting this may be a more general feature of how disease-associated substitutions localize in allosterically coupled proteins. This mirrors a broader, proteome-wide trend: pan-cancer analyses using Gaussian/elastic network models have independently reported that somatic missense mutations are preferentially positioned near dynamically defined hinge residues and motion-coupled hotspot communities across hundreds of genes ^[34, 35]^, indicating that the mutation-hinge coincidence we describe here for three systems reflects a more general structural principle rather than a property specific to EGFR, GlyR, or GLUT5. GLUT5 now presents a metabolically distinct but conceptually parallel outcome: three mutations acting through different structural entry points converge on an inward-shifted, strongly substrate-retaining transporter phenotype. Across these systems, the potentially selected feature may therefore be the protein-level conformational or functional endpoint rather than a unique residue or local structural mechanism. The repeated emergence of similar phenotypes from independent mutational routes makes this convergence itself a mechanistic observation worth testing experimentally and suggests a route by which evolving cancer-cell populations may tune otherwise ordinary cellular machines to support survival and proliferation.

## Methods

### Mutation mapping, three-dimensional clustering, and conservation

Cancer-associated missense mutations in SLC2A5 were retrieved from COSMIC and pooled across cancer types[36]. COSMIC variants are reported in human SLC2A5 numbering. Because the rat and bovine GLUT5 structural templates are shifted by one residue relative to the human sequence, the modeled variants corresponding to human R132K, G200E, and G287S are referred to in the structural and MD analyses as R131K, G199E, and G286S, respectively. For consistency, structural-template numbering is used for the modeled systems unless explicitly indicated otherwise. Mutation positions were mapped onto the outward-open rat GLUT5 structure (PDB 4YBQ), using the C-alpha atom of each residue as its spatial coordinate. Raw three-dimensional clustering was calculated by summing the number of reported mutation events at each position together with mutation events at neighboring residues whose C-alpha atoms fell within a 9 A sphere. This produced a local mutation-density score independent of sequence adjacency. The resulting profile was subsequently integrated with evolutionary conservation scores obtained fromConSurf ^[37]^, with particular attention to highly conserved positions (scores 8-9), to prioritize spatial mutation clusters likely to affect function. An exploratory comparison of recurrent mutation clusters in GLUT1, GLUT3, and GLUT5 was performed for family-level context but was not used to select the three variants studied by MD. A summary of selected recurrent mutations is provided in Supplementary Table S2, and the unweighted three-dimensional clustering profile is shown in Supplementary Figure S1A.

Candidate regions were prioritized by considering mutation recurrence, raw and conservation-weighted three-dimensional clustering, structural interface location, and the ENM-derived mechanical context described below. This procedure identified R131K, G199E, and G286S as representative variants in TM4, TM6, and TM7a, respectively.

### Elastic-network, state-specific contact, and coevolution analyses

Intrinsic GLUT5 motions were analyzed with the Essential Dynamics-refined Elastic Network Model (ED-ENM)^[27]^ using the outward-open 4YBQ and inward-open 4YB9 structures. After structural alignment, the experimental inward-outward displacement was represented as a C-alpha transition vector and compared with individual low-frequency normal modes using the normalized mode-transition overlap. Residue fluctuations derived from the transition-relevant low-frequency modes were used to identify local minima in mobility; these minima were transferred onto the mutation-clustering profile as candidate mechanically constrained hinge or anchoring positions.

Residue-residue dynamical correlations were calculated from the first ten normal modes for each end state to characterize collective coupling between secondary-structure regions. State-specific conserved contacts were obtained by comparing residue-contact networks in 4YBQ and 4YB9 and retaining highly conserved positions (ConSurf scores 8-9). These analyses were used as mechanistic context rather than as independent statistical tests of mutation enrichment. The complete ENM correlation maps are shown in Supplementary Figure S2; the conserved state-specific contact analysis is summarized in Supplementary Figure S1B.

Coevolutionary context was assessed from an archived analysis generated with the MISTIC server^[28]^. The server-generated Circos representation was used qualitatively to identify high-mutual-information nodes and long-range network connections surrounding recurrent mutation sectors. Because the original MISTIC web server is no longer available, the archived output was retained for visualization and supplementary interpretation; no new MISTIC calculations were performed for the present study. The archived network visualization used for this interpretation is provided in Supplementary Figure S3.

### System preparation

Initial models of GLUT5 were prepared from experimentally resolved inward- and outward-facing structures. The inward-open state was based on bovine GLUT5 in the inward-facing conformation (PDB 4YB9), while the outward-open state was based on rat GLUT5 in the outward-facing conformation (PDB 4YBQ). For each starting conformation, wild-type GLUT5 and the three mutant variants (R131K, G199E, G286S) were generated. Point mutations were introduced using the CHARMM-GUI mutator tool into the corresponding inward- or outward-open GLUT5 structures prior to membrane embedding ^[38, 39]^. Mutated side chains were selected in conformations compatible with the local environment and inspected to avoid steric clashes with neighboring residues, transmembrane helices, and the central substrate-binding cavity. The resulting wild-type and mutant models were used for ligand docking and membrane-system construction. Fructose-bound systems were prepared by docking fructose into the central substrate-binding cavity of both GLUT5 conformations using AutoDock Vina with default parameters ^[40]^. Docked poses were evaluated based on their position within the canonical sugar-binding region and their compatibility with previously reported GLUT5 substrate-recognition residues, including Q166, Q287, Q288, N293, S391, H418, and W419. The selected fructose pose for each conformational state was retained for construction of the membrane-embedded simulation systems. Membrane-embedded GLUT5 systems were constructed using the CHARMM-GUI Membrane Builder. Each wild-type or mutant protein was inserted into a POPC lipid bilayer (∼200 POPC molecules), solvated with TIP3P water, and neutralized with NaCl to a final concentration of 150 mM. The CHARMM36m force field was used together with CHARMM-compatible parameters for POPC lipids, water, ions, and fructose.

### Molecular dynamics simulations

All membrane-embedded GLUT5 systems were energy-minimized and equilibrated using the standard CHARMM-GUI Membrane Builder protocol for membrane proteins, with positional restraints gradually released to relax the protein, lipid bilayer, solvent, and ions before production dynamics. Production simulations were carried out at 303.0 K using the Nosé–Hoover thermostat and at 1.0 bar using the Parrinello–Rahman barostat with semi-isotropic pressure coupling ^[41, 42]^. Bonds involving hydrogen atoms were constrained using LINCS, allowing a 2 fs integration timestep ^[43]^. Short-range van der Waals and electrostatic interactions used a 12 Å cutoff, and long-range electrostatics were treated with particle-mesh Ewald under periodic boundary conditions ^[44, 45]^. Trajectory coordinates were saved every 10 ps. For each system, four independent 1 μs replicas were performed from different initial random seeds, giving 4 μs of sampling per condition and 64 μs of total simulation time across 16 variant-state-ligand conditions (WT, R131K, G199E, and G286S, each in inward- and outward-open starting conformations, with apo and fructose-bound simulations). Trajectories were corrected for periodic-boundary conditions and fitted to the corresponding starting-state reference structure using protein Cα atoms; inward-open systems were aligned to the inward-open reference and outward-open systems to the outward-open reference. Global structural stability was assessed from the Cα RMSD of each trajectory relative to its starting structure. Local residue flexibility was evaluated from Cα RMSF, calculated separately for each replica and compared across wild-type and mutant systems. The full per-condition simulation summary is provided in Supplementary Table S1.

### Principal component analysis

PCA was used to describe the conformational space sampled by GLUT5 simulations relative to experimentally resolved states of the sugar-porter transport cycle. A reference ensemble was built from 24 GLUT-family and homologous sugar-transporter structures spanning inward-facing, outward-facing, and intermediate states, including GLUT5 (4YB9, 4YBQ), human GLUT1 (6THA), human GLUT3 (4ZW9, 4ZWC, 5C65), bacterial XylE (4GBY, 4GBZ, 4GC0), and the Plasmodium falciparum hexose transporter PfHT1 (6M20, 6RW3); the complete structure list is provided in Supplementary Table S3. Structures were manually aligned and trimmed to retain equivalent C-alpha atoms shared across the ensemble, the covariance matrix was computed from this aligned selection, and the dominant eigenvectors defined the principal conformational axes. MD trajectories were fitted using the same C-alpha selection and projected onto these components, allowing simulated conformations to be compared within a common landscape defined by experimentally observed sugar-transporter states, following and extending our previous cross-species ensemble analysis ^[25]^.

### Central-channel pocket analysis

The central channel pocket was analyzed using mdpocket to monitor pocket-volume changes during the simulations ^[46]^. Pocket detection was performed on the MD trajectories and manually restricted to the cavity within the protein interior corresponding to the central transport channel, excluding peripheral or surface-exposed pockets. Pocket volume was extracted per system and replica and analyzed separately for inward- and outward-open systems and for apo/ligand-bound conditions, using both frame-wise distributions and per-replica averages. Channel geometry was additionally profiled with the HOLE program along the permeation axis, using residues 166, 287, 288, 293, 391, 418, and 419 to define the reference pathway ^[47]^. Aggregate structural metrics are summarized in Supplementary Table S4, and the HOLE radius profiles are shown in Supplementary Figure S9.

### Ligand hydrogen-bond analysis

Hydrogen bonds between fructose and GLUT5 were calculated from the MD trajectories using VMD’s hydrogen-bond analysis tools, considering both fructose as donor/protein as acceptor and protein as donor/fructose as acceptor ^[48]^. Bonds were identified using a donor–acceptor heavy-atom distance cutoff of 3.5 Å and a donor–hydrogen–acceptor angle of at least 150°; only direct fructose–protein hydrogen bonds were retained (water-mediated bonds excluded). Residue occupancies were calculated as the fraction of analyzed frames in which each residue formed a direct hydrogen bond with fructose.

### Solvent-accessible surface area (SASA) analysis

SASA was calculated using GROMACS tools to quantify solvent exposure of the GLUT5 substrate-binding cavity and of fructose. Predefined index groups selected the protein, fructose, and binding-site cavity residues; both total SASA over time and per-residue SASA profiles were computed for the binding-site cavity. Binding-site cavity SASA was calculated for apo trajectories and for ligand-conditioned protein-only trajectories; for ligand-containing trajectories, SASA was calculated using the combined protein–fructose surface, with matched ligand-bound frames analyzed both with fructose removed and with fructose retained. Residue shielding was quantified as the difference between residue-level cavity SASA in apo versus ligand-present simulations. Fructose SASA time series are shown in Supplementary Figure S10.

## Author Contributions

M.F., A.M. and L.O. designed the study. L.O. and A.M. performed the computational prioritization and structural analyses; A.M. and M.F. performed and analyzed the molecular-dynamics simulations. L.O. conceived the project, designed analysis and supervised the project. All authors interpreted the results and wrote the manuscript.

## Data Availability

The experimental structures used as modeling templates are publicly available from the Protein Data Bank. Molecular-dynamics trajectories and curated structural ensembles are available from the corresponding author upon reasonable request.

## Acknowledgments

L.O. acknowledges financial support from Cancerfonden Junior Investigator Award (CF 21 0305 JIA) and Project Grants (CF 21 1471 Pj, CF 24 3801 Pj) as well as Vetenskapsrådet Starting Grant (VR 2021-02248) and Karolinska Institutet, and computational resources from the National Academic Infrastructure for Supercomputing in Sweden (NAISS 2025/3-6)

