## Supplementary Figures and Tables for "Conformational convergence of structurally distinct cancer-associated GLUT5 mutations promote fructose capture and retention"


**Table S1.** Summary of simulations.

| Starting structure | Variant | Replica – simulation length | RMSD AVG ± SD |
| --- | --- | --- | --- |
| 4ybq (apo) | WT | R1: 1000 ns | R1: 2.73 ± 0.40 Å |
| | | R2: 1000 ns | R2: 2.52 ± 0.43 Å |
| | | R3: 1000 ns | R3: 2.52 ± 0.26 Å |
| | | R4: 1000 ns | R4: 2.62 ± 0.31 Å |
| | R131K | R1: 1000 ns | R1: 2.76 ± 0.25 Å |
| | | R2: 1000 ns | R2: 2.44 ± 0.27 Å |
| | | R3: 1000 ns | R3: 2.31 ± 0.27 Å |
| | | R4: 1000 ns | R4: 2.48 ± 0.33 Å |
| | G199E | R1: 1000 ns | R1: 3.15 ± 0.35 Å |
| | | R2: 1000 ns | R2: 3.11 ± 0.37 Å |
| | | R3: 1000 ns | R3: 2.70 ± 0.28 Å |
| | | R4: 1000 ns | R4: 2.17 ± 0.21 Å |
| | G286S | R1: 1000 ns | R1: 2.23 ± 0.20 Å |
| | | R2: 1000 ns | R2: 2.40 ± 0.18 Å |
| | | R3: 1000 ns | R3: 2.69 ± 0.31 Å |
| | | R4: 1000 ns | R4: 2.61 ± 0.34 Å |
| 4ybq (ligand-bound) | WT | R1: 1000 ns | R1: 2.58 ± 0.31 Å |
| | | R2: 1000 ns | R2: 2.97 ± 0.38 Å |
| | | R3: 1000 ns | R3: 2.95 ± 0.34 Å |
| | | R4: 1000 ns | R4: 2.41 ± 0.24 Å |
| | R131K | R1: 1000 ns | R1: 2.82 ± 0.29 Å |
| | | R2: 1000 ns | R2: 2.49 ± 0.22 Å |
| | | R3: 1000 ns | R3: 2.79 ± 0.31 Å |
| | | R4: 1000 ns | R4: 2.42 ± 0.35 Å |
| | G199E | R1: 1000 ns | R1: 2.88 ± 0.27 Å |
| | | R2: 1000 ns | R2: 2.70 ± 0.31 Å |
| | | R3: 1000 ns | R3: 3.00 ± 0.32 Å |
| | | R4: 1000 ns | R4: 2.64 ± 0.33 Å |
| | G286S | R1: 1000 ns | R1: 2.11 ± 0.16 Å |
| | | R2: 1000 ns | R2: 2.43 ± 0.20 Å |
| | | R3: 1000 ns | R3: 2.62 ± 0.37 Å |
| | | R4: 1000 ns | R4: 2.84 ± 0.28 Å |
| 4yb9 (apo) | WT | R1: 1000 ns | R1: 4.19 ± 0.71 Å |
| | | R2: 1000 ns | R2: 3.54 ± 0.33 Å |
| | | R3: 1000 ns | R3: 3.47 ± 0.32 Å |
| | | R4: 1000 ns | R4: 3.37 ± 0.41 Å |
| | R131K | R1: 1000 ns | R1: 3.61 ± 0.43 |
| | | R2: 1000 ns | R2: 3.90 ± 0.52 Å |
| | | R3: 1000 ns | R3: 3.68 ± 0.34 Å |
| | | R4: 1000 ns | R4: 3.80 ± 1.02 Å |
| | G199E | R1: 1000 ns | R1: 3.73 ± 0.49 Å |
| | | R2: 1000 ns | R2: 3.41 ± 0.28 Å |
| | | R3: 1000 ns | R3: 2.98 ± 0.27 Å |
| | | R4: 1000 ns | R4: 3.67 ± 0.41 Å |
| | G286S | R1: 1000 ns | R1: 4.04 ± 0.53 Å |
| | | R2: 1000 ns | R2: 3.18 ± 0.37 Å |
| | | R3: 1000 ns | R3: 3.75 ± 0.35 Å |
| | | R4: 1000 ns | R4: 3.10 ± 0.27 Å |
| 4yb9 (ligand-bound) | WT | R1: 1000 ns | R1: 4.02 ± 0.50 Å |
| | | R2: 1000 ns | R2: 4.09 ± 0.44 Å |
| | | R3: 1000 ns | R3: 3.30 ± 0.36 Å |

| | | |
| --- | --- | --- |
| | R4: 1000 ns | R4: 3.49 ± 0.32 Å |
| R131K | R1: 1000 ns | R1: 3.86 ± 0.54 Å |
| | R2: 1000 ns | R2: 3.47 ± 0.45 Å |
| | R3: 1000 ns | R3: 3.74 ± 0.26 Å |
| | R4: 1000 ns | R4: 3.40 ± 0.26 Å |
| G199E | R1: 1000 ns | R1: 3.33 ± 0.34 Å |
| | R2: 1000 ns | R2: 3.67 ± 0.43 Å |
| | R3: 1000 ns | R3: 3.69 ± 0.39 Å |
| | R4: 1000 ns | R4: 3.19 ± 0.30 Å |
| G286S | R1: 1000 ns | R1: 3.76 ± 0.46 Å |
| | R2: 1000 ns | R2: 4.06 ± 0.48 Å |
| | R3: 1000 ns | R3: 3.47 ± 0.27 Å |
| | R4: 1000 ns | R4: 3.29 ± 0.34 Å |

**Table S2. Selected COSMIC mutations based on mutational clustering (summary). Residue positions use human SLC2A5/COSMIC numbering.**

| Residue | COSMIC substitutions | Structural location | Primary tumour tissues | COSMIC count |
| --- | --- | --- | --- | --- |
| 33 | G33E | TM1 | Liver | 2 |
| 62 | M62I | TM1 | Liver, Skin | 2 |
| 66 | P66S | TM2 | Skin | 6 |
| 68 | T68M | TM2 | Breast, Large intestine, Oesophagus | 3 |
| 79 | P79Q, P79L | TM2 | Lung, Skin | 2 |
| 81 | G81V | TM2 | Lung | 1 |
| 82 | G82R | TM2 | Skin | 1 |
| 111 | V111M | TM3 | Prostate | 1 |
| 113 | A113E, A113V | TM3 | Endometrium, Lung | 3 |
| 116 | M116R | TM3 | Lung | 1 |
| 131 | S131F | TM4 | Skin | 3 |
| 132 | R132K | TM4 | Skin | 2 |
| 133 | L133V | TM4 | Large intestine | 2 |
| 193 | P193S, P193Q | TM6 | Large intestine, Liver, Skin | 3 |
| 197 | G197V | TM6 | Thyroid | 2 |
| 200 | G200R, G200E | TM6 | Skin | 6 |
| 204 | A204T, A204G, A204V | TM6 | Central nervous system, Haematopoietic and lymphoid, Skin | 4 |
| 237 | L237M | Intracellular region | Endometrium | 1 |
| 238 | R238C | Intracellular region | Large intestine, Urinary tract | 4 |
| 239 | G239S | Intracellular region | Large intestine, Liver | 2 |
| 287 | G287S, G287C, G287D | TM7 | Central nervous system, Large intestine, Lung | 4 |
| 300 | A300T, A300V | TM7 | Large intestine, Stomach | 2 |
| 302 | Q302K, Q302R | TM7 | Haematopoietic and lymphoid, Thyroid | 3 |
| 349 | F349L | TM9 | Large intestine | 1 |
| 408 | R408W, R408Q | TM11 | Adrenal gland, Liver, Skin | 3 |
| 409 | P409S, P409L | TM11 | Endometrium, Skin | 2 |
| 433 | I433V | TM11 | Large intestine | 1 |
| 434 | Q434H | TM11 | Stomach | 2 |
| 446 | A446D | TM12 | Endometrium | 1 |
| 447 | V447M | TM12 | Large intestine, Stomach | 3 |

**Table S3.** PDB ensemble used for PCA.

| PDB ID | Transporter | Organism | Conformational state | Position on the PC1 axis |
| --- | --- | --- | --- | --- |
| 4YBQ | GLUT5 | Rattus norvegicus | Outward-open | 0.00 |
| 5C65 | GLUT3 | Homo sapiens | Outward-open | 2.19 |
| 4ZWC | GLUT3 | Homo sapiens | Outward-open | 3.74 |
| 7SPS | GLUT3 | Homo sapiens | Outward-open | 4.33 |
| 6M2L | ht1 | Plasmodium falciparum | Outward-open | 6.13 |
| 7CRZ | GLUT3 | Homo sapiens | Outward-open | 6.43 |
| 4ZWB | GLUT3 | Homo sapiens | Outward-occluded | 6.45 |
| 6N3I | XylE | Escherichia coli | Outward-open | 6.64 |
| 7SPT | GLUT3 | Homo sapiens | Outward-open | 6.99 |
| 4ZW9 | GLUT3 | Homo sapiens | Outward-occluded | 7.35 |
| 4GC0 | XylE | Escherichia coli | Outward-open | 7.63 |
| 4GBY | XylE | Escherichia coli | Outward-open | 8.01 |
| 4GBZ | XylE | Escherichia coli | Outward-open | 8.54 |
| 6M20 | ht1 | Plasmodium falciparum | Outward-open | 10.18 |
| 6RW3 | ht1 | Plasmodium falciparum | Fully occluded | 10.41 |
| 4JA3 | XylE | Escherichia coli | Inward-occluded | 48.90 |
| 4YB9 | GLUT5 | Bos taurus | Inward-open | 49.91 |
| 6THA | GLUT1 | Homo sapiens | Inward-open | 53.91 |
| 4PYP | GLUT1 | Homo sapiens | Inward-open | 54.53 |
| 5EQH | GLUT1 | Homo sapiens | Inward-open | 54.72 |
| 5EQG | GLUT1 | Homo sapiens | Inward-open | 54.85 |
| 5EQI | GLUT1 | Homo sapiens | Inward-open | 57.12 |
| 4QIQ | XylE | Escherichia coli | Inward-open | 64.01 |
| 4JA4 | XylE | Escherichia coli | Inward-open | 64.57 |

**Table S4**. Avg ± SD for transporter heuristic variables in MD 4000 ns metatrajectories

| Condition | | RMSD (Å) | TM7 bending angle (degrees) | Extracellular gates value (Å) | Intracellular gates value (Å) | Central pocket volume ($Å^3$) |
|---|---|---|---|---|---|---|
| Outward-open (apo) | WT | 2.60 ± 0.10 | 141.66 ± 17.91 | 14.41 ± 1.99 | 10.51 ± 0.12 | 1,500.3 ± 267.0 |
| | R131K | 2.50 ± 0.19 | 136.97 ± 12.33 | 14.68 ± 2.98 | 10.77 ± 0.29 | 1,610.1 ± 398.6 |
| | G199E | 2.78 ± 0.45 | 146.17 ± 11.34 | 16.69 ± 1.38 | 10.68 ± 0.17 | 1,507.4 ± 140.4 |
| | G286S | 2.49 ± 0.21 | 162.06 ± 6.76 | 18.54 ± 2.63 | 10.77 ± 0.49 | 1,437.3 ± 317.6 |
| Outward-open (ligand-bound) | WT | 2.73 ± 0.28 | 149.28 ± 13.07 | 15.98 ± 3.25 | 10.93 ± 0.23 | 1,827.8 ± 582.8 |
| | R131K | 2.63 ± 0.20 | 142.32 ± 15.06 | 15.15 ± 1.70 | 10.78 ± 0.22 | 1,536.3 ± 232.7 |
| | G199E | 2.80 ± 0.16 | 140.33 ± 8.58 | 13.88 ± 2.08 | 10.96 ± 0.76 | 1,984.3 ± 177.6 |
| | G286S | 2.50 ± 0.31 | 148.35 ± 11.76 | 15.83 ± 1.43 | 10.56 ± 0.25 | 1,769.7 ± 331.4 |
| Inward-open (apo) | WT | 3.64 ± 0.37 | 116.25 ± 10.75 | 10.06 ± 0.42 | 14.78 ± 1.64 | 1,853.0 ± 16.4 |
| | R131K | 3.75 ± 0.13 | 118.65 ± 13.16 | 10.05 ± 1.21 | 15.30 ± 1.79 | 2,251.3 ± 394.8 |
| | G199E | 3.45 ± 0.34 | 112.00 ± 16.20 | 9.73 ± 1.38 | 14.40 ± 1.41 | 2,122.6 ± 458.7 |
| | G286S | 3.52 ± 0.45 | 123.08 ± 6.06 | 10.24 ± 0.24 | 15.27 ± 0.53 | 2,162.3 ± 85.3 |
| Inward-open (ligand-bound) | WT | 3.73 ± 0.39 | 120.29 ± 8.62 | 11.01 ± 0.40 | 15.00 ± 0.83 | 2,589.8 ± 132.8 |
| | R131K | 3.62 ± 0.22 | 105.36 ± 18.09 | 9.02 ± 0.87 | 14.06 ± 1.04 | 2,020.0 ± 349.4 |
| | G199E | 3.47 ± 0.25 | 120.73 ± 13.37 | 10.76 ± 0.96 | 15.04 ± 0.90 | 2,712.3 ± 534.3 |
| | G286S | 3.64 ± 0.34 | 119.09 ± 15.94 | 10.49 ± 2.10 | 16.15 ± 1.66 | 2,188.8 ± 457.0 |

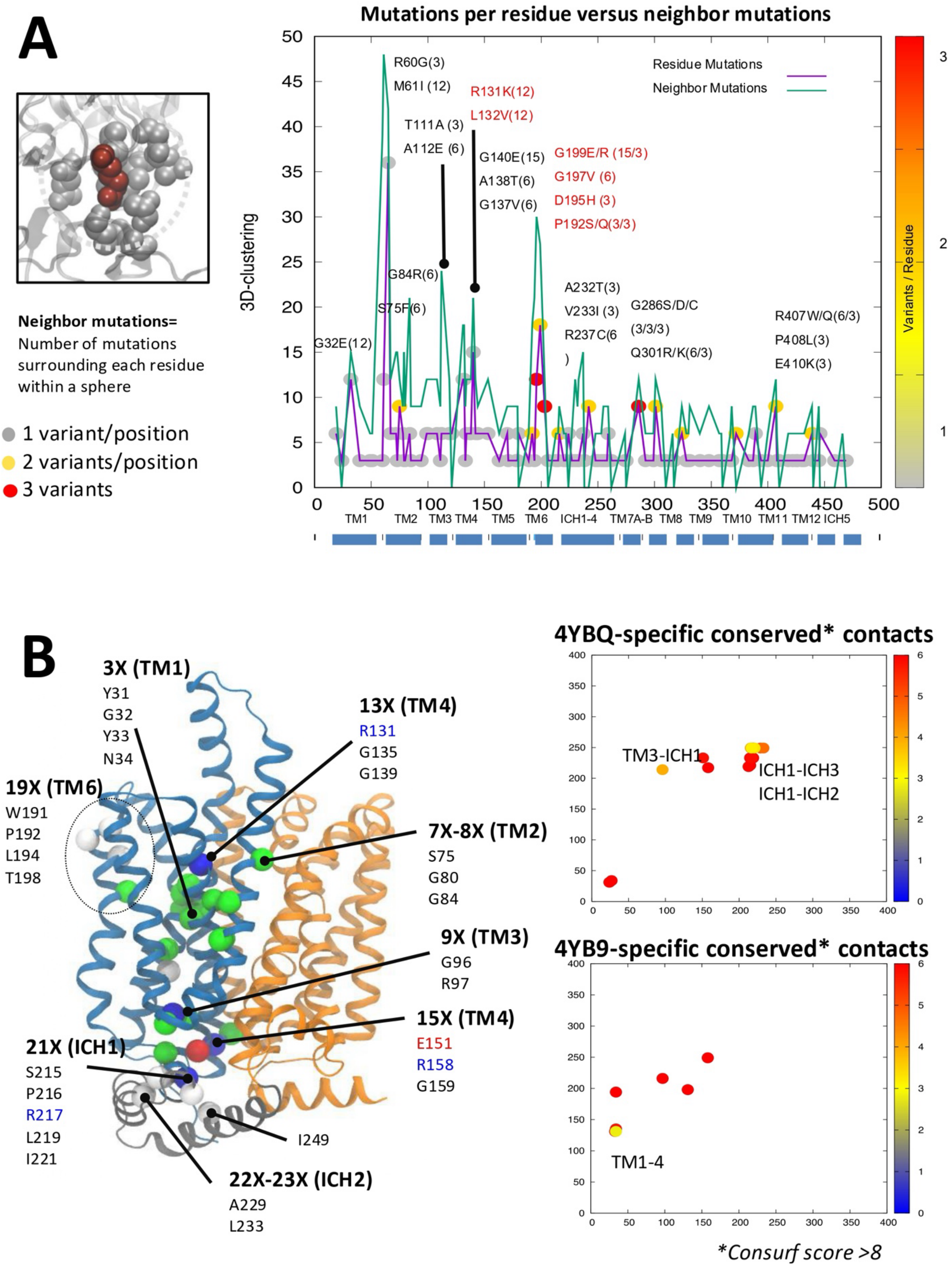


**Supplementary Figure S1. (A)** Raw three-dimensional clustering of cancer-associated SLC2A5 mutations before conservation weighting in the resting outward-facing conformation. (**B)** Highly conserved state-specific contact networks in outward-open and inward-open GLUT5.

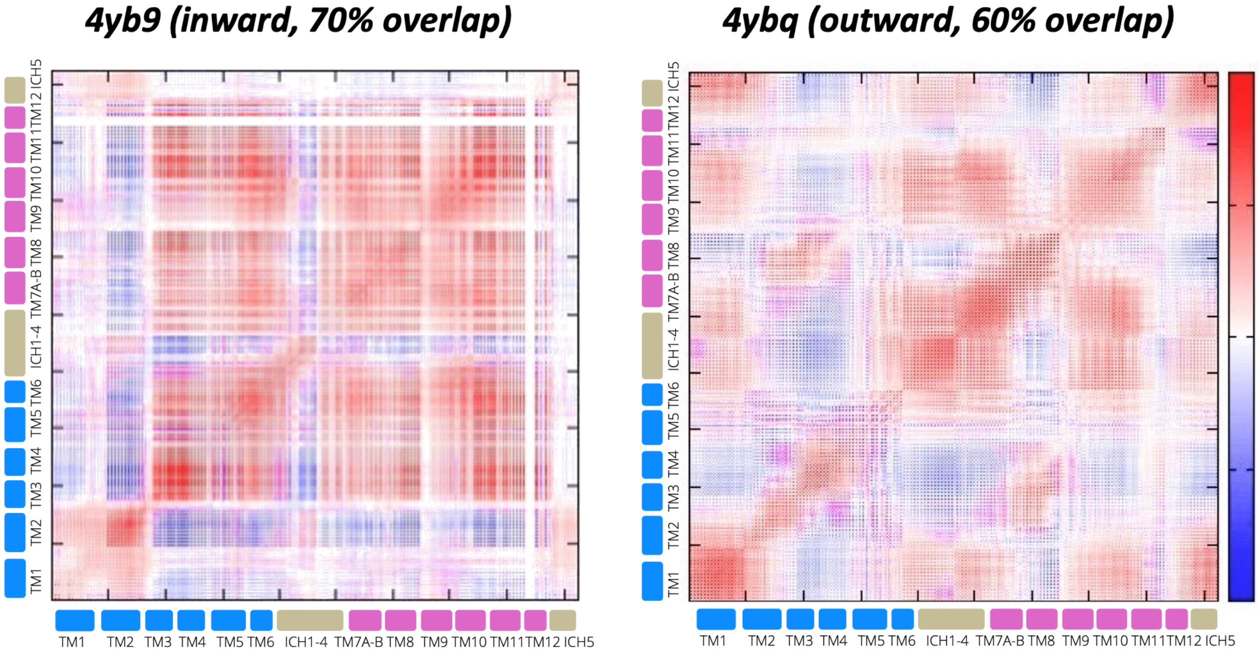



**Supplementary Figure S2.** State-dependent dynamical residue-residue correlations from ENM-NMA.

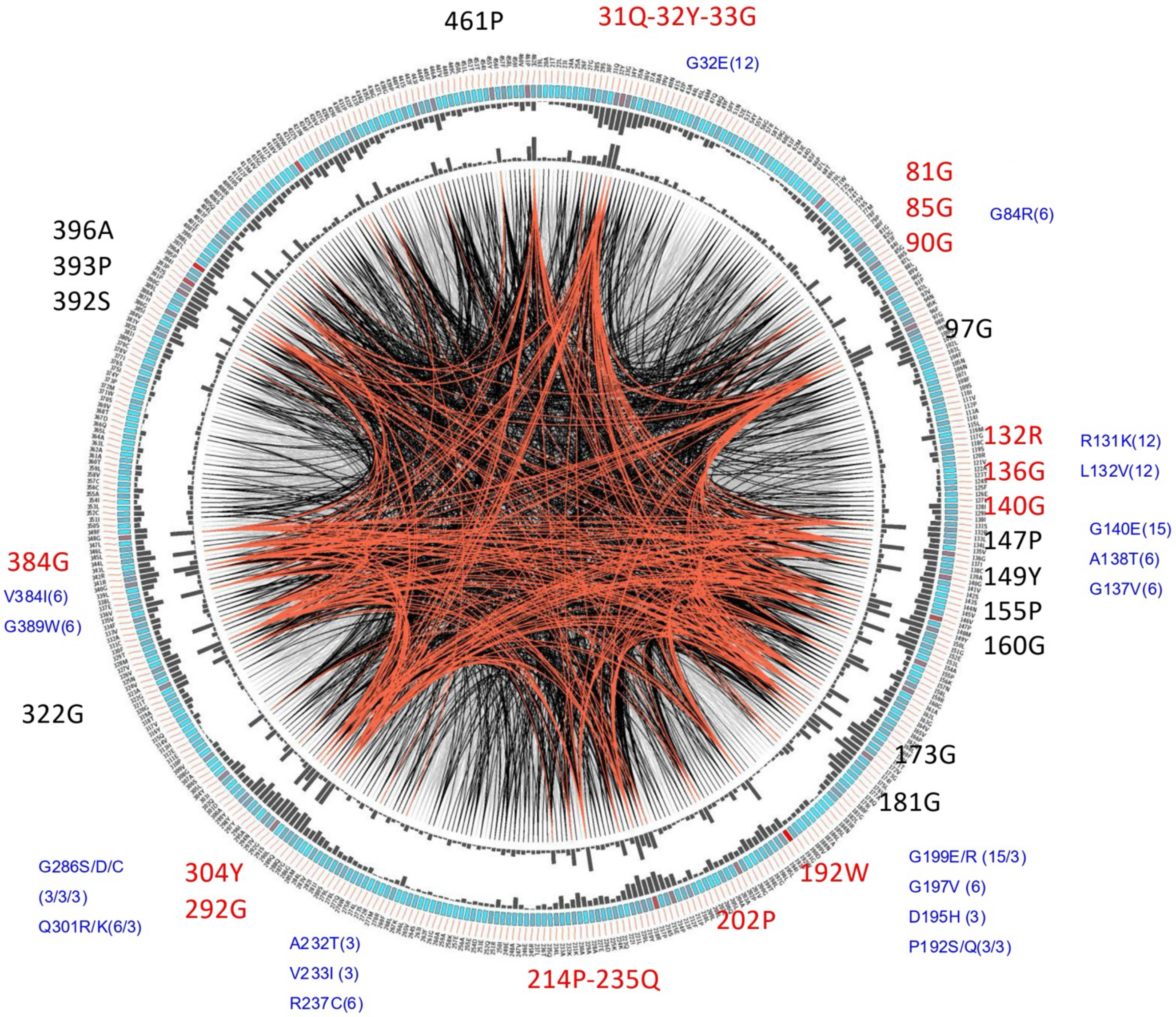


**Supplementary Figure S3.** MISTIC mutual-information network for GLUT5.

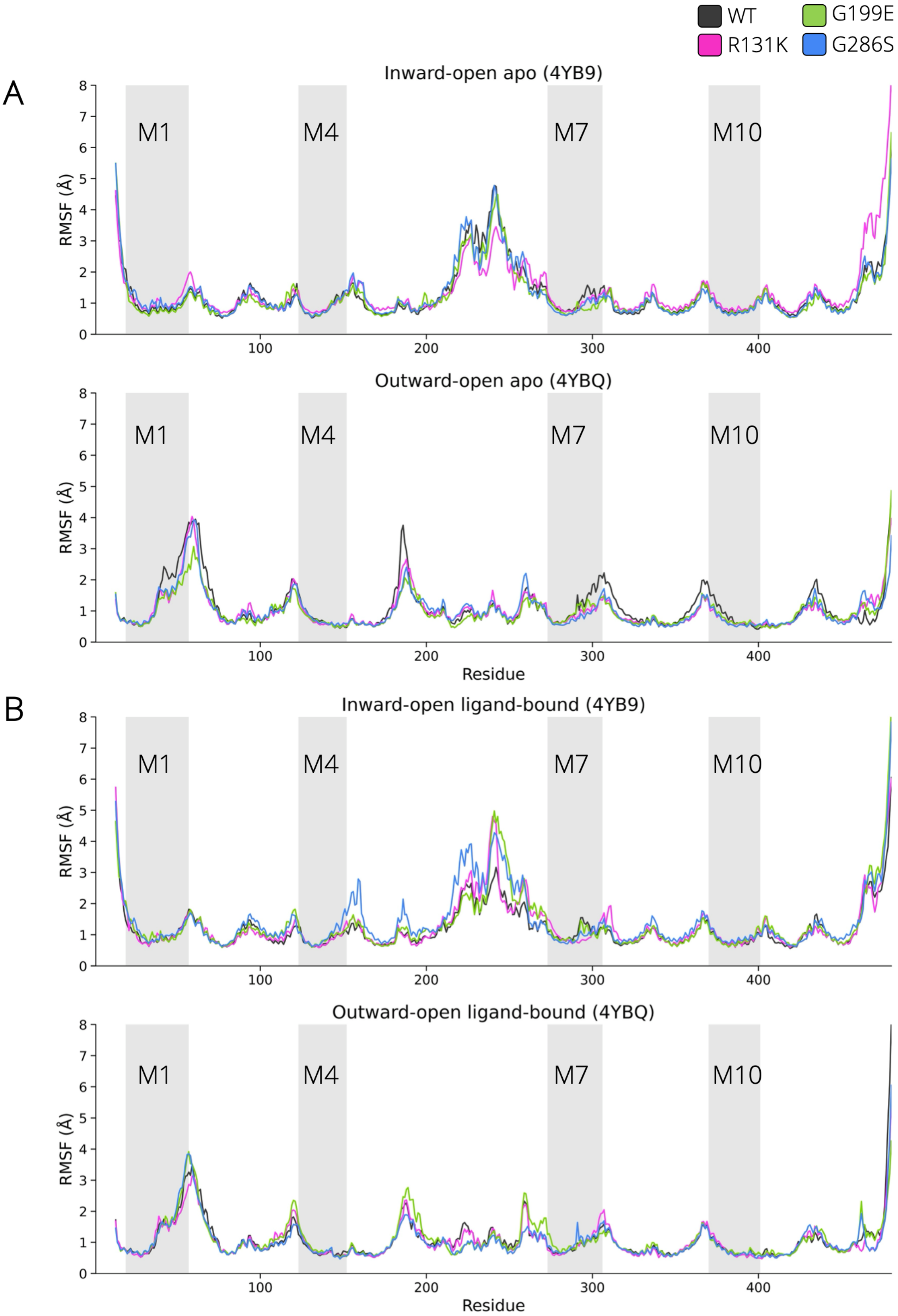


**Supplementary Figure S4 (A-B).** Cα RMSF profiles for WT, R131K, G199E, and G286S, calculated from four independent 1 µs MD replicas per condition. **(A)** Apo and **(B)** fructose-bound simulations, with inward-open (4YB9) and outward-open (4YBQ) starting conformations shown in the upper and lower panels, respectively. Colors correspond to WT (dark gray), R131K (magenta), G199E (green), and G286S (blue).

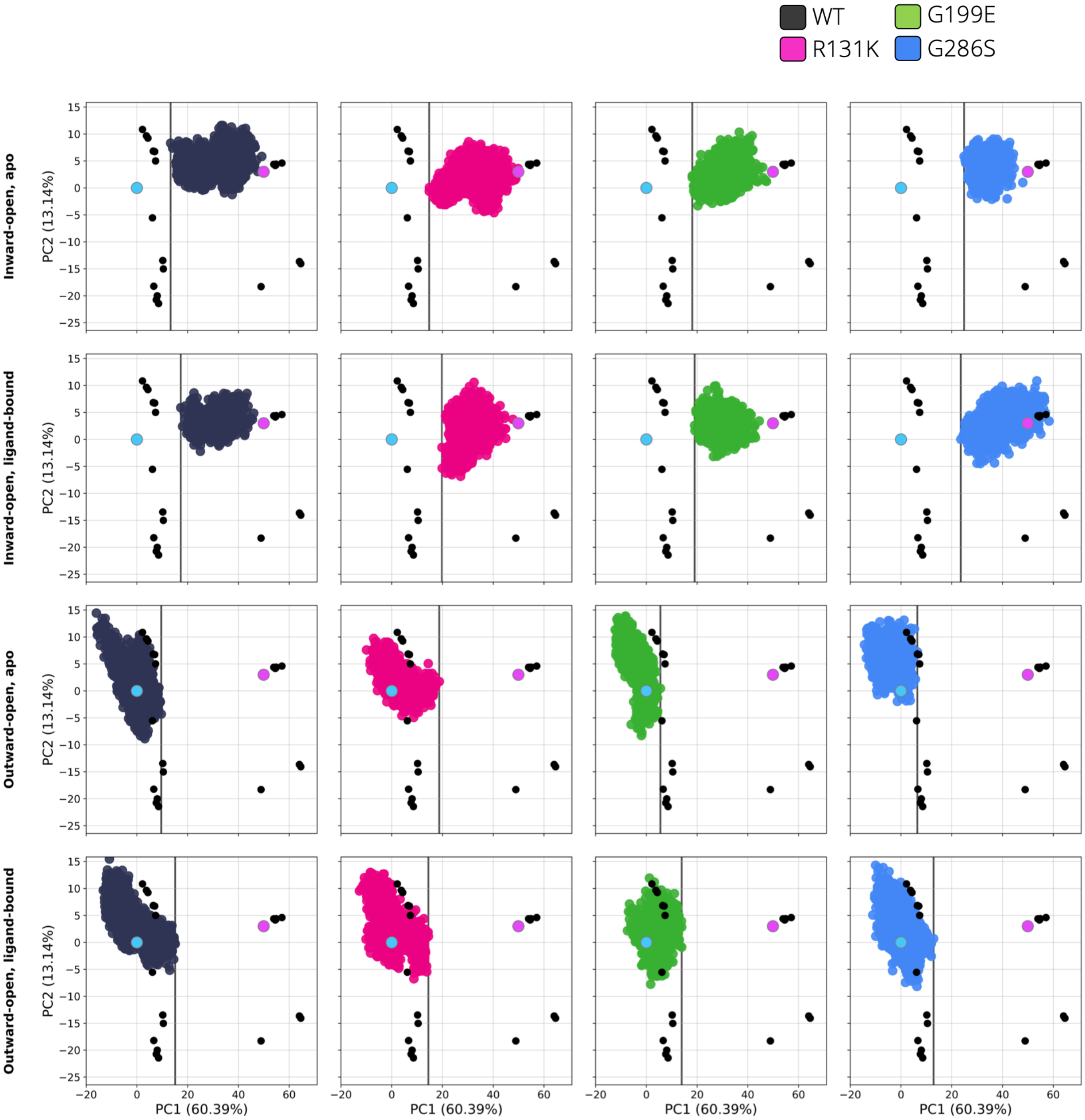


**Supplementary Figure S5.** Projection of GLUT5 MD trajectories onto the principal component analysis (PCA) conformational space. For each condition, four independent 1 µs MD replicas were projected together onto the first two principal components (PC1 and PC2). Rows correspond to the inward-open apo, inward-open ligand-bound, outward-open apo, and outward-open ligand-bound simulations, respectively. Columns correspond to WT, R131K, G199E, and G286S. Colored points represent the MD trajectories, while black points represent the experimental structures included in the PCA. Vertical black lines mark the leftmost and rightmost PC1 values sampled by simulations initiated from the inward-open and outward-open conformations. The light-blue and pink markers indicate the reference positions of the 4YBQ and 4YB9 structures, respectively.

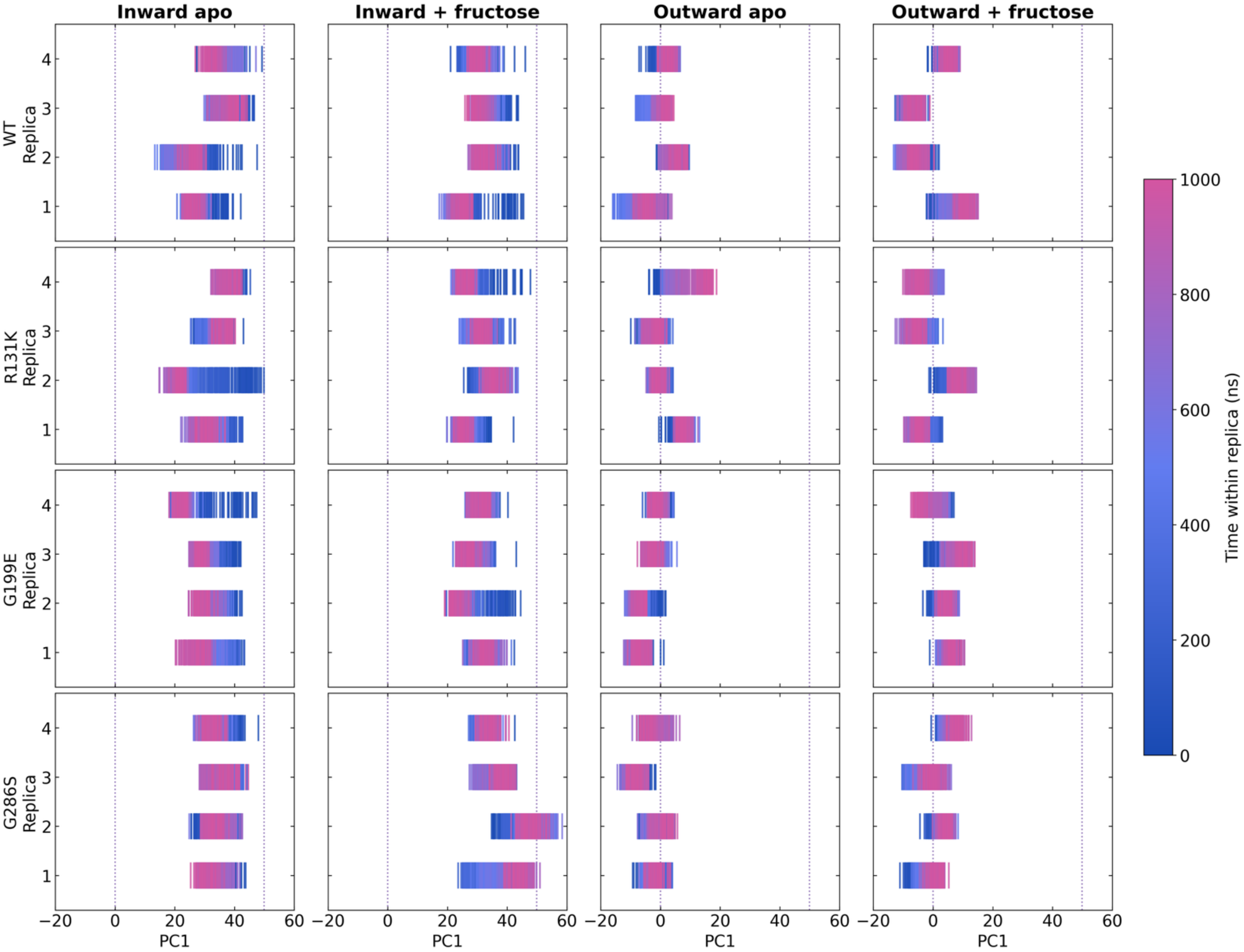


**Supplementary Figure S6.** Time-resolved projection of GLUT5 MD trajectories onto the first principal component (PC1) of the PCA conformational space. Four independent 1 µs MD replicas are shown separately for each condition. Each horizontal stripe represents the range of PC1 positions sampled by an individual replica, with vertical lines indicating sampled MD frames. Colors encode simulation time within each replica, progressing from blue (0 ns) to pink (1000 ns). Vertical dotted lines indicate the reference PC1 positions of the outward-open (4YBQ) and inward-open (4YB9) experimental structures, respectively.

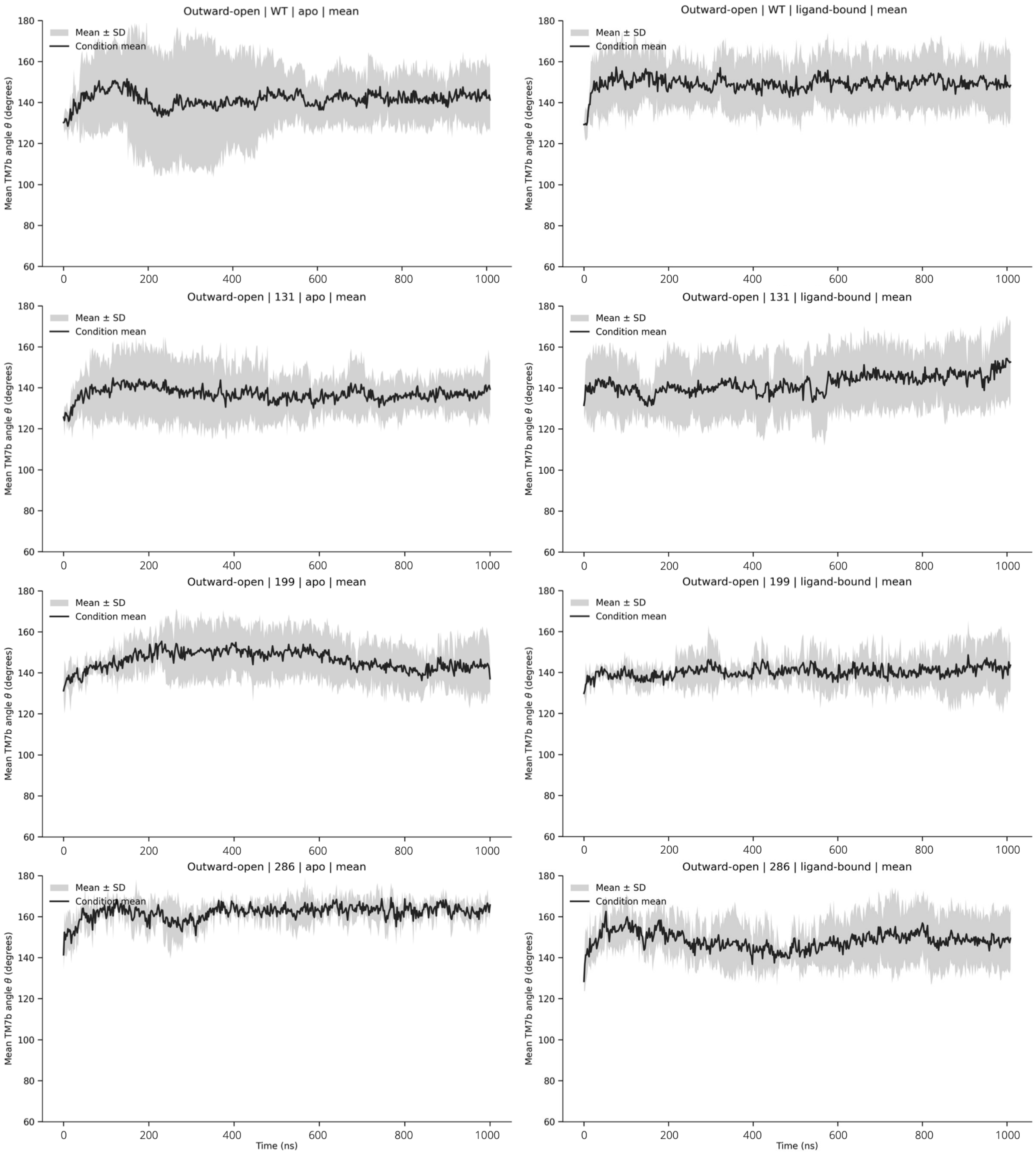


**Supplementary Figure S7. Time evolution of the TM7 bending angle ($\theta$) in outward-open GLUT5 simulations initiated from the 4YBQ structure. The bending angle was calculated throughout four independent 1**µs MD replicas for WT, R131K, G199E, and G286S in apo (left column) and fructose-bound (right column) conditions. Rows correspond to WT, R131K, G199E, and G286S, respectively. Black lines represent the mean bending angle across the four replicas, while gray shaded regions indicate ±1 standard deviation, illustrating the variability between independent simulations.

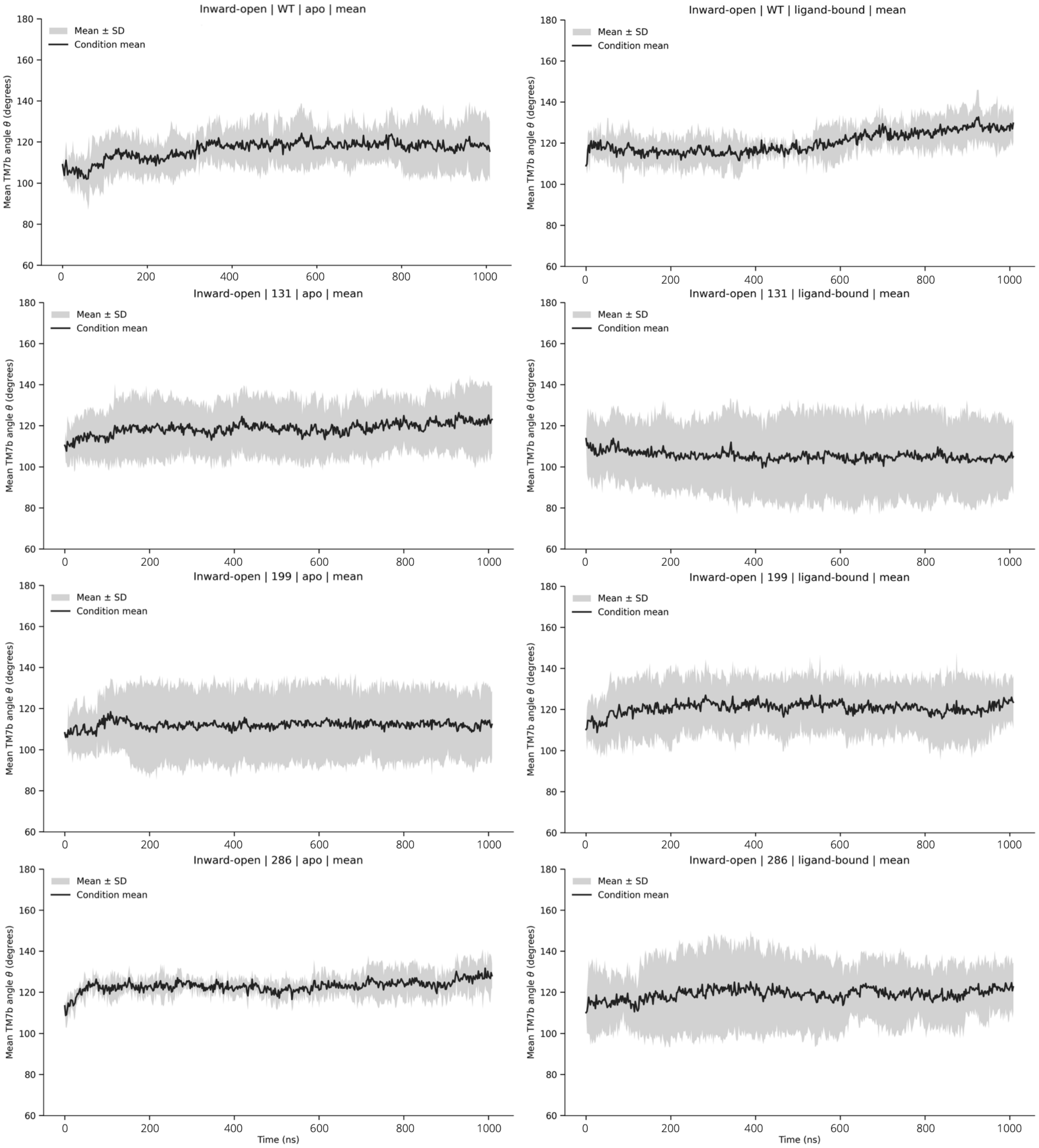


**Supplementary Figure S8.** Time evolution of the TM7 bending angle ($\theta$) in inward-open GLUT5 simulations initiated from the 4YB9 structure. The angle was calculated throughout four independent 1 µs MD replicas for WT, R131K, G199E, and G286S under apo (left column) and fructose-bound (right column) conditions. Rows correspond to WT, R131K, G199E, and G286S, respectively. Black lines represent the mean bending angle across four replicas, while gray shaded regions indicate ±1 standard deviation. Inward-open systems generally maintained smaller TM7 angles than outward-open systems. Fructose binding was associated with a particularly pronounced reduction in the mean bending angle for R131K, whereas WT and G199E showed modest increases or gradual changes over the trajectories.

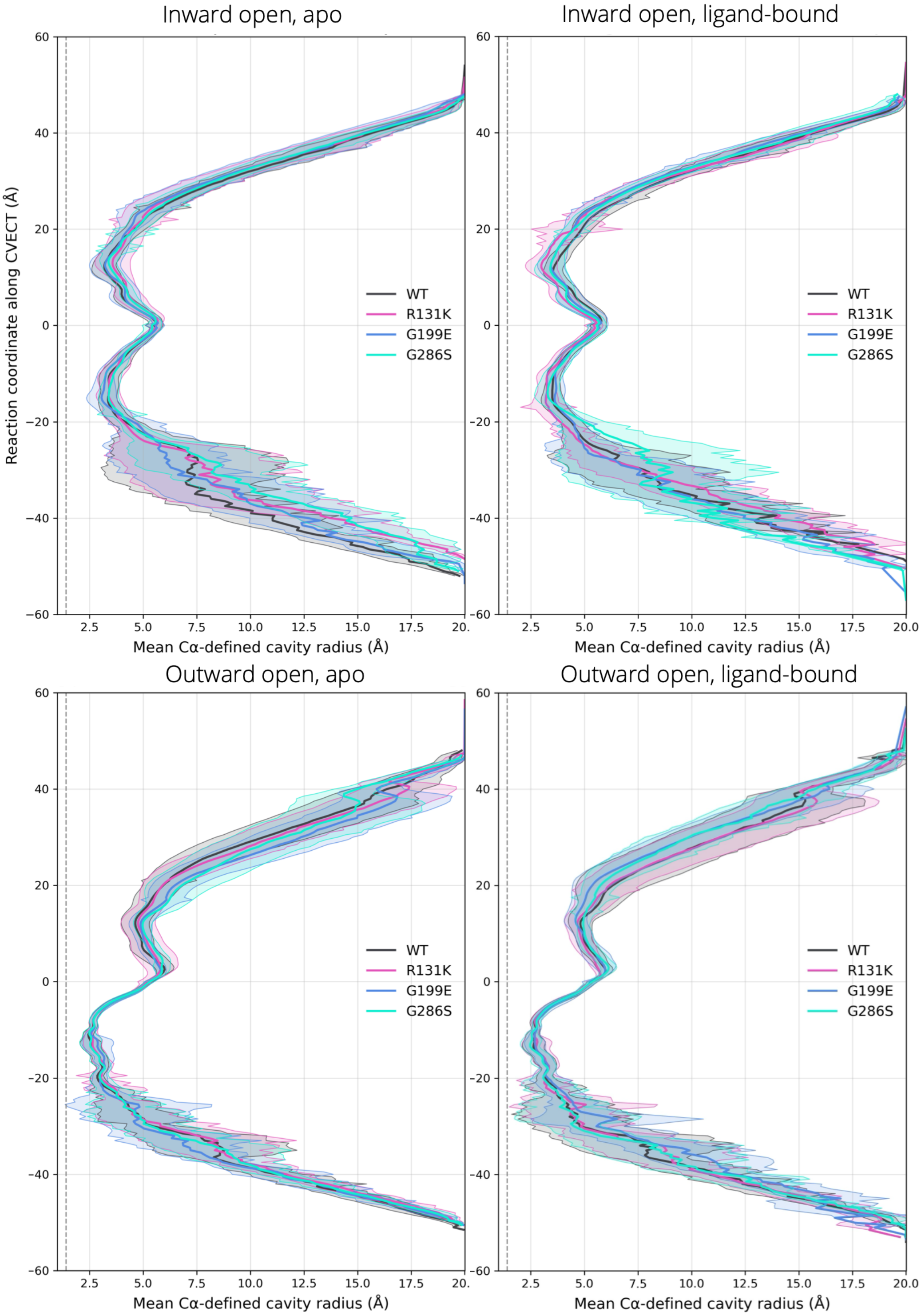



**Supplementary Figure S9.** Channel-radius profiles of WT GLUT5 and the R131K, G199E, and G286S mutants calculated using HOLE analysis. The upper panels correspond to inward-open simulations initiated from 4YB9, and the lower panels to outward-open simulations initiated from 4YBQ, with apo (left) and fructose-bound (right) conditions shown separately. The channel radius was calculated along the permeation axis using a Cα-based representation of the protein, with the reference pathway defined by residues 166, 287, 288, 293, 391, 418, and 419. Solid lines represent the mean radius profiles, while shaded regions indicate the variability across sampled conformations.

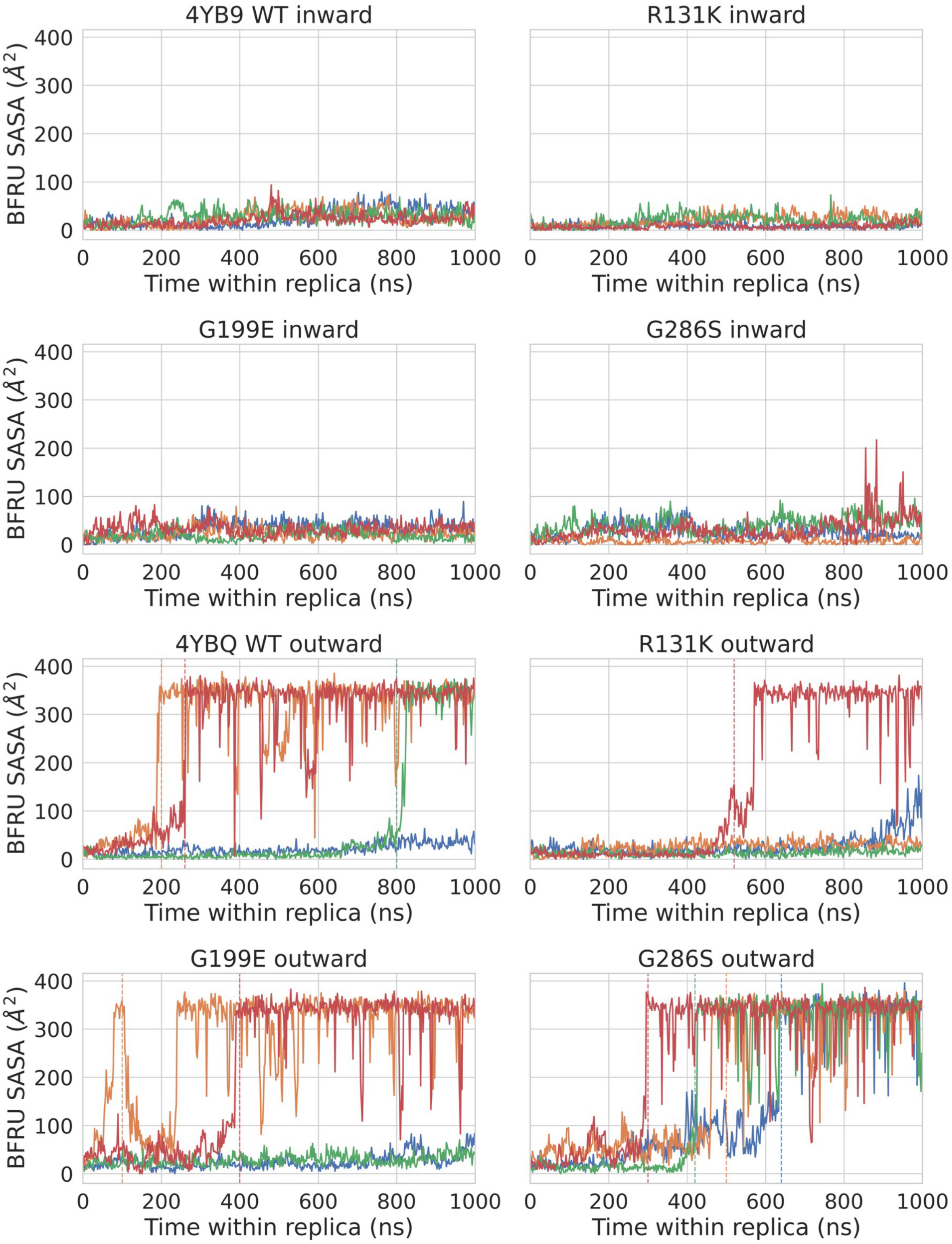



**Supplementary Figure S10.** Time evolution of fructose solvent-accessible surface area (SASA) in inward- and outward-open GLUT5 simulations. The upper four panels correspond to inward-open simulations initiated from 4YB9, while the lower four panels represent outward-open simulations initiated from 4YBQ. Each panel shows four independent 1 μs MD replicas, indicated by different colors. Fructose SASA was calculated throughout the trajectories to monitor changes in ligand solvent exposure, with lower values indicating greater burial within the protein and higher values indicating increased solvent accessibility. In inward-open simulations, fructose generally remained relatively shielded from the solvent across all variants, with occasional increases in exposure. In contrast, outward-open simulations exhibited pronounced increases in fructose SASA, frequently reaching approximately 300–370 $Å^2$, consistent with ligand escape from the binding cavity into the extracellular solvent.
